# Poly(A) polymerases active in reconstituted 3’ processing of mammalian mRNA precursors

**DOI:** 10.64898/2026.12.07.771912

**Authors:** Florian Kluge, Marcell Lederer, Mareike Heilmann, Elmar Wahle, Uwe Kühn

## Abstract

A reconstituted system for 3’ end processing of mammalian pre-mRNAs depends on poly(A) polymerase (PAP) for both polyadenylation and the preceding endonucleolytic RNA cleavage. We have used this system to assay different PAPs for their ability to participate in both reactions. Of the three ‘canonical’ human PAPs, PAP-γ had a 20fold higher catalytic efficiency in polyadenylation than PAP-α which in turn was 20fold more efficient than PAP-β. Polyadenylation depends on two specificity factors, mammalian polyadenylation specificity factor (mPSF), binding the polyadenylation signal AAUAAA, and the nuclear poly(A) binding protein (PABPN1), binding the growing poly(A) tail. All three PAPs were stimulated by both specificity factors, but the effect of PABPN1 on PAP-γ was modest. Only PAP-α and PAP-γ were active in cleavage of pre-mRNA, although the inactivity of PAP-β may reflect the low sensitivity of the assay. Terminal nucleotidyltransferase 1 (TENT1 alias U6 TUTase or STAR-PAP) is a member of the family of ‘non-canonical’ PAPs or terminal nucleotidyltransferases. The enzyme has been reported to replace canonical PAP in cleavage and polyadenylation of specific pre-mRNAs. Although TENT1 had PAP activity, it preferred UTP over ATP as a substrate and was limited to the addition of a few nucleotides, i. e. did not generate the long poly(A) tails characteristic for mRNAs. TENT1 was unable to substitute for canonical PAP in 3’ cleavage of pre-mRNA. Finally, we could not confirm a reported stimulation of TENT1 by phosphatidylinositol 4,5-bisphosphate. Overall, our data do not support a role of TENT1 in 3’ processing of pre-mRNA.

## Introduction

During processing of mRNA precursors in the cell nucleus, almost all eukaryotic mRNAs receive non-encoded poly(A) tails at their 3’ ends, which are involved in translation initiation and in the regulation of mRNA half-life (Jackson et al. 2010; Eisen et al. 2020).

Canonical poly(A) polymerases (PAPs) are the enzymes responsible for template-independent poly(A) tail synthesis. These enzymes act as parts of large multiprotein complexes that are responsible for generating the mature 3‘ ends of mRNAs from extended precursors (Xiang et al. 2014; Kumar et al. 2019; Boreikaite and Passmore 2023). The processing complex first cleaves the precursor at one of a few defined positions downstream of the coding sequence. The 3‘-OH generated by the cleavage reaction then serves as a primer for canonical PAP, which adds the poly(A) tail using ATP as the activated precursor. Poly(A) polymerase is integrated into the processing complex and recruited to its RNA substrate by interaction with a protein factor termed, in mammals, mammalian polyadenylation specificity factor (mPSF). mPSF consists of four subunits, among which WDR33 and CPSF30 jointly recognize the AAUAAA polyadenylation signal, hFIP1 is the main tether for PAP, and CPSF160 serves as a central scaffold (Chan et al. 2014; Schonemann et al. 2014; Clerici et al. 2018; Sun et al. 2018; Hamilton et al. 2019). mPSF is one of two subcomplexes of the cleavage and polyadenylation specificity factor (CPSF). The other CPSF subcomplex is termed mammalian cleavage factor (mCF) and is composed of CPSF73, the endonuclease responsible for pre-mRNA cleavage, its inactive paralog CPSF100, and symplekin (Mandel et al. 2006; Sullivan et al. 2009; Sun et al. 2020; Boreikaite et al. 2022; Schmidt et al. 2022).

Whereas PAP has a low affinity for RNA and no noticeable specificity for any particular primer sequence, mPSF binds with high affinity and specificity to the polyadenylation signal AAUAAA (Chan et al. 2014; Schonemann et al. 2014; Clerici et al. 2018; Sun et al. 2018). The recruitment of PAP by mPSF is thus responsible for the specificity of polyadenylation for AAUAAA-containing primers. The interaction of mammalian PAP with mPSF is relatively weak. Perhaps for this reason, efficient poly(A) tail synthesis in mammals is supported by a second specificity factor, the nuclear poly(A) binding protein (PABPN1), which binds the growing poly(A) tail and assists mPSF in tethering PAP to the substrate RNA (Bienroth et al. 1993; Kerwitz et al. 2003; Schonemann et al. 2014; Kuhn et al. 2017). Cooperative recruitment of PAP by PABPN1 and mPSF results in processive poly(A) tail extension and is also involved in poly(A) tail length control, i. e. the synthesis of a relatively homogeneous population of poly(A) tails peaking at a length of about 230 nucleotides. In *S. cerevisiae*, PAP is a stably bound subunit of the equivalent of mPSF, termed the polymerase module (Casanal et al. 2017). An ortholog of PABPN1 does not exist, and the mechanism of length control is different (Turtola et al. 2021).

Protein factors required for the 3’ processing reaction were initially identified by experiments in which HeLa cell nuclear extract was fractionated and the fractions were assayed for their ability to reconstitute the reaction in appropriate combinations. These experiments revealed that PAP is required not only for polyadenylation, but also participates in the RNA cleavage reaction (Takagaki et al. 1988; Christofori and Keller 1989). Recent reconstitution of the reaction from recombinant proteins confirmed a dependence of RNA cleavage on poly(A) polymerase but not its catalytic activity (Schmidt et al. 2022). In an independently developed reconstitution system, poly(A) polymerase was dispensable for cleavage (Boreikaite et al. 2022), but this system was simplified by the deletion of intrinsically disordered regions from many of the processing factors. A participation of PAP in pre-mRNA cleavage is also supported by the fact that the intermediate in the reaction, the product of RNA cleavage, is not normally visible, i. e. cleavage and polyadenylation are tightly coupled. This suggests the presence of PAP in the protein complex catalyzing RNA cleavage.

On the basis of sequence similarity, mammals have a small family of canonical PAPs consisting of three members. The first to be described (Raabe et al. 1991; Wahle et al. 1991) is now called PAP-α (encoded by PAPOLA); the biochemical functions of mammalian canonical PAP described above were discovered in studies of this enzyme. PAP-α has a conserved globular N-terminal domain of 513 amino acids, which is sufficient for catalytic function and stimulation by mPSF and PABPN1 and also supports the role of PAP in RNA cleavage (Martin and Keller 1996; Martin et al. 2000; Schmidt et al. 2022) A C-terminal disordered domain is phosphorylated by cyclin-dependent kinases. Phosphorylation inhibits PAP activity and downregulates the enzyme’s activity during mitosis (Colgan et al. 1996). The paralog PAP-γ (encoded by PAPOLG) arose from a gene duplication of PAPOLA (Kyriakopoulou et al. 2001; Perumal et al. 2001; Topalian et al. 2001) and was discovered later. Like PAP-α, PAP-γ is localized in the cell nucleus. Experiments with partially purified factors revealed that the enzyme can be stimulated by CPSF and also functions in RNA cleavage (Kyriakopoulou et al. 2001; Topalian et al. 2001). This functional similarity to PAP-α is consistent with a high conservation of the N-terminal catalytic domain (76% sequence identity). Whether PAP-γ cooperates with PABPN1 has not been tested. The third family member, PAP-β, is encoded by the intronless PAPOLB gene and specifically expressed in the testis (Zhao and Manley 1996; Kashiwabara et al. 2000; Lee et al. 2000). Its N-terminal domain is even more similar to PAP-α than PAP-γ (91% sequence identity), and a basal poly(A) polymerase activity has been found experimentally. However, PAP-β has been reported to be localized in the cytoplasm, which would be inconsistent with a function in the processing of mRNA precursors. The phenotype of knock-out mice supports a role of PAP-β activity in the cytoplasmic poly(A) tail extension of specific mRNAs during sperm development (Kashiwabara et al. 2002; Kashiwabara et al. 2016). Whether PAP-β cooperates with mPSF and/or PABPN1 and can function in pre-mRNA cleavage has not been examined.

A second family of enzymes distantly related to canonical PAPs has been termed ‘non-canonical’ poly(A) polymerases (ncPAPs) or terminal nucleotidyl transferases (TENTs) (Warkocki et al. 2018; Liudkovska and Dziembowski 2021). The family encompasses not only poly(A) polymerases but also terminal uridilyl transferases (TUTases), which extend primer RNAs by short oligo(U) tails. The family of human TENTs has eleven members. Eight of these are known or suspected to add AMP residues to various substrate RNAs. Well-studied functions of specific family members include the cytoplasmic elongation of mRNA poly(A) tails resulting in stabilization and sometimes enhanced translation of these RNAs; the addition of short oligo(A) tails to various small RNAs to promote their 3‘ trimming or complete degradation by the exosome; and the polyadenylation of mitochondrial mRNAs. Two members of the ncPAPs, TENT3A (TUT4) and TENT3B (TUT7), act as TUTases, modifying different substrate RNAs including miRNAs and mRNAs (Yu and Kim 2020; Liudkovska and Dziembowski 2021).

The function of a final ncPAP family member, TENT1, is controversial. The enzyme was initially discovered by its ability to add U residues specifically to the 3‘ end of the spliceosomal U6 snRNA (Trippe et al. 1998; Trippe et al. 2003; Trippe et al. 2006); it was therefore called U6 TUTase and later TUT1. Whereas newly synthesized mammalian U6 RNA ends with four template-encoded U residues (Shchepachev and Azzalin 2013), mature U6 terminates in a U_5_ sequence with a 2’-3’ cyclic phosphate (Lund and Dahlberg 1992; Shchepachev et al. 2012). These ends are generated by two consecutive processing reactions: The primary transcript is first elongated by a variable number of UMP residues through TENT1 activity. The oligo(U) tails are then shortened by the 3’ exonuclease Mpn1 (Usb1), which leaves the cyclic phosphate on the RNA (Lund and Dahlberg 1992; Mroczek et al. 2012; Shchepachev et al. 2012). The role of TENT1 in U6 RNA modification has been supported by RNAi experiments (Mroczek et al. 2012). The enzyme was re-discovered in a screen for proteins interacting with the phosphatidylinositol 4-phosphate 5-kinase PIPKIα and termed speckle-targeted PIP5K1A-regulated poly(A) polymerase (Star-PAP) (Mellman et al. 2008). The following claims were made for Star-PAP: The enzyme overproduced in *E. coli* has PAP activity, synthesizing long polymers with a preference for ATP versus UTP, and this activity is stimulated by phosphatidylinositol 4,5-bisphosphate (Mellman et al. 2008). Star-PAP associates with subunits of the pre-mRNA 3’ processing complex and is required for the 3’ processing of specific mRNAs induced by oxidative stress, e. g. the heme oxygenase-1 (HO-1) mRNA (Mellman et al. 2008; Laishram and Anderson 2010). In this function, the enzyme binds specifically to a region of HO-1 mRNA upstream of the AAUAAA polyadenylation signal (Laishram and Anderson 2010). Finally, it was reported that specific cleavage of HO-1 mRNA can be reconstituted from Star-PAP, CPSF160 (= CPSF1) and CPSF73 (= CPSF3), all expressed in *E. coli* (Laishram and Anderson 2010). The plausibility of some of these claims will be examined in the Discussion.

Here we have used a reconstitution system for pre-mRNA 3’ processing (Schmidt et al. 2022) to examine the abilities of various PAPs to function in RNA cleavage and polyadenylation. We find that PAP-α and PAP-γ are active polymerases in AAUAAA-dependent polyadenylation and also support the RNA cleavage reaction. PAP-β is a weak polymerase and fails to support RNA cleavage. Although TENT1 has poly(A) polymerase activity, it prefers UTP over ATP and cannot substitute for canonical PAP in the cleavage of mRNA precursors.

## Results

### Canonical PAPs strongly differ in their polyadenylation activity

The three canonical PAPs, full-length proteins as well as the catalytic domains, were overproduced and purified (**Fig. 1A**). Production of the full-length proteins in *E. coli* avoided the complications of regulatory phosphorylations (Colgan et al. 1996). Enzymatic steady-state parameters were determined for the full-length proteins in assays measuring the elongation of varying concentrations of an A_46_ primer by radioactive AMP in the presence of Mg^2+^ (Wahle 1991b; Kuhn et al. 2017). A fixed concentration of [α-^32^P]-ATP was used. Although this analysis had certain limitations (see Materials and Methods), data could be fitted to the Michaelis-Menten equation and were useful for a comparison of the three enzymes. All three had similar polymerase activities at saturating concentrations of primer, with k_cat_ near 5/s (**Fig. 1B-D and Table 1**). However, enzymes differed strongly in their affinities for the primer as measured by the K_M_: PAP-α had an intermediate K_M_ near 5 µM. In contrast, PAP-β had a twentyfold lower affinity with a K_M_ of ∼ 100 µM and hence a catalytic efficiency (k_cat_/K_M_) some 20fold lower than that of PAP-α. This accounts for the low activity under standard assay conditions (see **Fig. 2** below). PAP-γ utilized the primer most efficiently with a K_M_ of ∼ 0.3 µM and thus had the highest polymerase activity, with k_cat_/K_M_ ∼ twentyfold higher than that of PAP-α.

**Fig 1.**
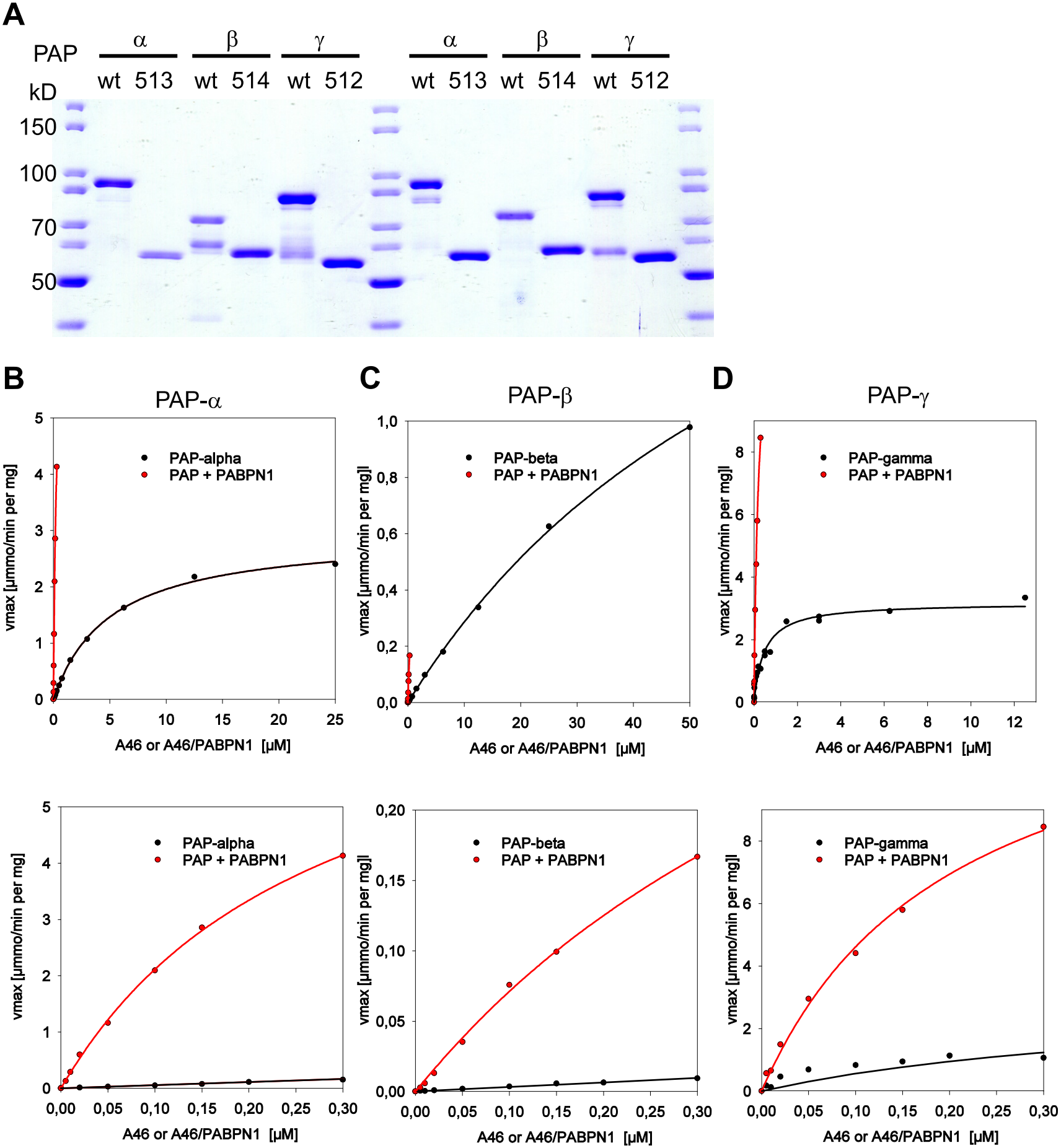
Canonical poly(A) polymerases differ in RNA affinity and stimulation by PABPN1. (A) Coomassie-stained SDS-polyacrylamide gel of purified canonical poly(A) polymerases and their N-terminal catalytic domains. Numbers above the lanes indicate the last amino acid of the N-terminal domain construct. For each protein two independent preparations are shown. 1 µg of the indicated protein was loaded per lane. (B, C, D) Activities of PAP-α (B), PAP-β (C) and PAP-γ (D) at different RNA concentrations. Incorporation of radioactively labelled AMP during a 30 min incubation was measured by absorption to DEAE paper (see Material and Methods). Black curves represent the result for the substrate RNA A_46_ alone, and red curves show the results for A_46_ complexed with PABPN1 (1:3 ratio at t=0 min). Data were fitted to the Michaelis-Menten equation. Each lower plot is an enlargement of the low concentration range in the upper plot. Representative single experiments are shown.

**Fig. 2.**
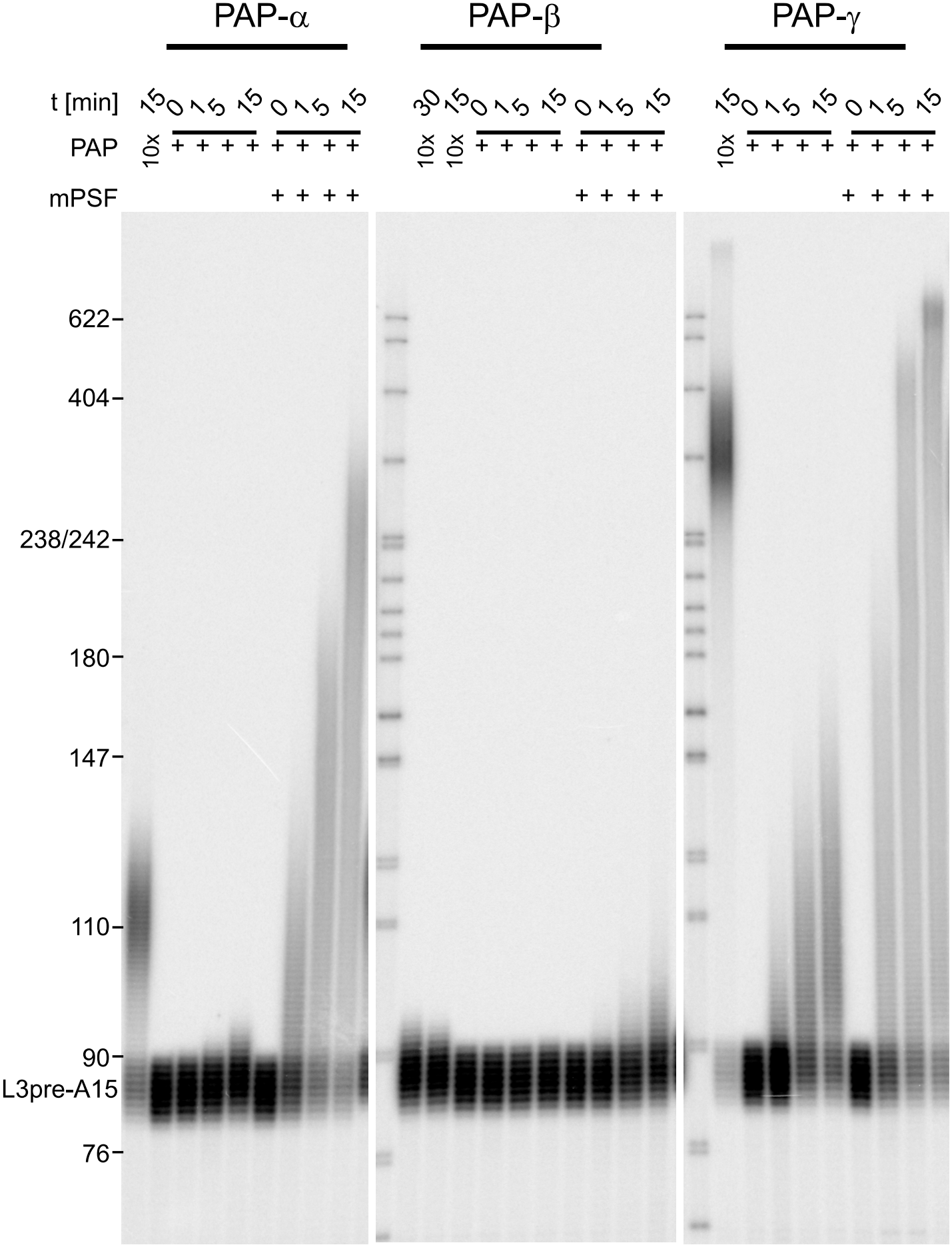
Canonical PAPs are stimulated by mPSF Canonical PAPs were tested for their ability to be stimulated by mPSF. Reactions contained 80 fmol (4 nM) radiolabelled L3pre-A_15_ RNA as a substrate and 8 fmol PAP-ɑ or PAP-γ or 80 fmol PAP-β. As controls, 10x amounts of PAP were used where indicated. Where indicated, 80 fmol mPSF was added. Reactions were carried out as described in Materials and Methods. At the times indicated, reactions were stopped and RNA was purified and applied to a denaturing 6% polyacrylamide gel and analyzed by phosphoimaging. Length standards are indicated on the left.

**Table 1:** Steady-state parameters of canonical poly(A) polymerases.

| **Substrat** |  | **PAP-alpha** | **PAP-beta** | **PAP-gamma** |
|---|---|---|---|---|
| **A<sub>46</sub>** | **V<sub>max</sub>** [µmol/min·mg] | 3.6 ± 0.5 | 3. 2 ± 0.6 | 2.6 ± 0.9 |
|  | **K<sub>M</sub>** [µM] | 5.2 ± 0.2 | 90.8 ± 17.0 | 0.3 ± 0.2 |
|  | **k<sub>cat</sub>** [1/s] | 5.0 ± 0.7 | 4.1 ± 1.0 | 3.7 ± 1.2 |
|  | **k<sub>cat</sub>/K<sub>M</sub>** [L/µmol·s] | 1.0 ± 0.2 | 0.05 ± 0.01 | 17.0 ± 8.4 |
| **A<sub>46</sub>/PABPN1** | **V<sub>max</sub>** [µmol/min·mg] | 7.5 ± 0.8 | 0.8 ± 0.3 | 9.9 ± 2.6 |
|  | **K<sub>M</sub>** [µM] | 0.25 ± 0.02 | 1.0 ± 0.4 | 0.21 ± 0.03 |
|  | **k<sub>cat</sub>** [1/s] | 10.4 ± 1.1 | 1.1 ± 0.4 | 13.9 ± 3.6 |
|  | **k<sub>cat</sub>/K<sub>M</sub>** [L/µmol·s] | 41.7 ± 3.6 | 1.0 ± 0.1 | 68.4 ± 18.7 |
| **Stimulation by PABPN1** |  | 44 | 22 | 4 |

Incorporation of [<sup>32</sup>P]-AMP was determined at different concentrations of A<sub>46</sub> as described in Materials and Methods. The incubation time was 30 min. Steady-state parameters were averaged from multiple experiments (PAP-α, n = 3; PAP-β, n = 3; PAP-γ, n = 4).

In the same type of assay, varying concentrations of the A_46_ primer complexed with PABPN1 were offered (**Fig. 1 and Table 1**). For PAP-α, the presence of PABPN1 caused only a twofold increase in k_cat_, but a fifteenfold decrease in K_M_, resulting in a ∼40fold increase in k_cat_/K_M_ and explaining the strong stimulation of PAP activity under standard conditions. This agrees with data reported earlier (Kerwitz et al. 2003) and is consistent with tethering of PAP-α by PABPN1. Unexpectedly, PAP-β suffered some decrease in catalytic activity in the presence of PABPN1, k_cat_ being decreased by a factor of ∼ 4. However, the dominant effect was again a strong decrease in K_M_. As a result, k_cat_/K_M_ increased by a factor of 20, but still remained ∼ 40fold below that of PAP-α. The catalytic activity of PAP-γ was increased fourfold by PABPN1. In this case, the K_M_ for the primer, being low to begin with, was not further reduced by PABPN1, and k_cat_/K_M_ was increased only by ∼ fourfold.

In summary, PAP-α and PAP-β are both strongly stimulated by PABPN1 through an increase in primer affinity, whereas PAP-γ is but modestly affected.

The ability of canonical PAPs to interact with mPSF was tested in a different type of assay: The AAUAAA-containing RNA L3pre-A_15_, which represents a cleaved and oligoadenylated intermediate in the polyadenylation reaction (Kerwitz et al. 2003), was used in a radiolabeled form at low concentration (4 nM), and its elongation by unlabeled ATP was tested in time-courses in the presence or absence of mPSF. PAP-α, used at 0.4 nM, barely extended the RNA during a 15 min incubation, as expected (**Fig, 2, left panel**). Addition of mPSF, at a concentration equimolar with the RNA, stimulated PAP activity more than tenfold as judged by a comparison to a reaction lacking mPSF but containing a tenfold increased concentration of PAP-α. PAP-β by itself had no detectable PAP activity, even though it was used at a tenfold higher concentration than PAP-α (4 nM) (**Fig. 2, middle panel**). This was consistent with its much lower activity in the [^32^P]-AMP incorporation assays (see above). Addition of mPSF elicited weak PAP activity. Primer elongation appeared somewhat stronger than in a reaction containing no mPSF but a tenfold elevated concentration of PAP-β (40 nM). PAP-γ, used at the same low concentration as PAP-α, had easily detectable PAP activity by itself, as expected from its higher primer affinity revealed by the steady-state data (**Fig. 2, right panel**). The activity was further stimulated by the addition of mPSF. The effect of mPSF was roughly comparable to that of a tenfold increase in PAP-γ concentration, although heterogeneity of products in the presence of mPSF made a comparison difficult.

In summary, the data shown in **Fig. 2** confirm the low activity of PAP-β and the high activity of PAP-γ. The assay also shows that all three canonical PAPs respond to mPSF, although PAP-β remains a poor enzyme even in its presence.

The catalytic activity of PAP-β is essential for its biological function in spermatogenesis (Kashiwabara et al. 2002; Zhuang et al. 2004; Kashiwabara et al. 2016). The enzyme’s poor polyadenylation activity *in vitro* suggests the possibility that the activity is enhanced *in vivo* by one or more yet unknown factors. PAP-β is specifically present in the cytoplasm of round spermatids (Kashiwabara et al. 2000). A testis-specific cytoplasmic poly(A) binding protein, PABPC3, is specifically expressed at the same stage (Feral et al. 2001). We therefore tested the possibility that PABPC3 might stimulate PAP-β. Although PABPC3, purified to near homogeneity, was able to bind poly(A), it was unable to stimulate the elongation of an A_46_ primer by PAP-β (**data not shown**).

Polyadenylation reconstituted with PAP-α produces poly(A) tails of a certain length, 200 – 250 nucleotides: mPSF and PABPN1 initially stimulate PAP in a cooperative manner, but PABPN1 appears to be able to disrupt the mPSF – PAP interaction once the tail has grown to the desired size. This leads to a switch from fast, processive to slow, distributive elongation, which practically terminates further elongation (Wahle 1991a; Wahle 1995; Keller et al. 2000; Kuhn et al. 2009). Since PAP-γ is poorly responsive to PABPN1, we tested whether reactions containing this PAP also show poly(A) tail length control. As expected, control reactions with PAP-α demonstrated the synergistic stimulation of poly(A) tail synthesis by mPSF and PABPN1 and the strong reduction of chain growth rate beyond a length of 200 – 250 nt (right half of **Fig. 3**). With PAP-γ, in contrast, the addition of PABPN1 provided little additional stimulation compared to reactions containing only mPSF. However, with continued incubation, the presence of PABPN1 caused the bulk of poly(A) tails to remain shorter than in the reaction containing just mPSF (left half of **Fig. 3**), with a length distribution fairly similar to that in the control reaction containing PAP-α and both specificity factors. Thus, PABPN1 can provide length control also with PAP-γ, presumably due to its ability to disrupt the contact between the enzyme and mPSF.

**Fig. 3.**
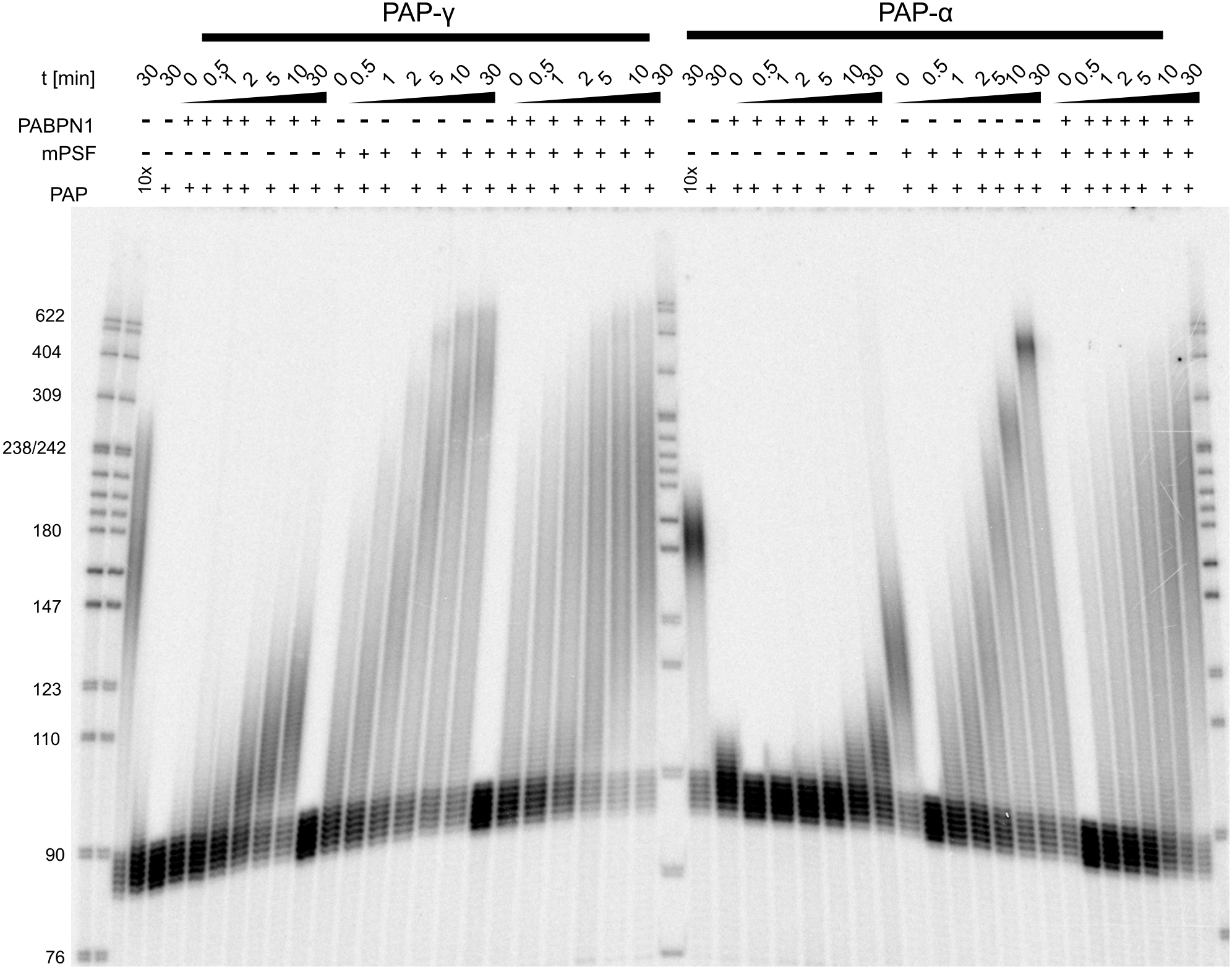
Poly(A) tail length control with PAP-α and PAP-γ Reactions contained 4 nM radiolabelled L3pre-A_15_ RNA as a substrate and 0.4 nM PAP as indicated. As controls, 10x amounts of PAP were used where indicated. Where indicated, 4nM mPSF and/or 100nM PABPN1 were added. Reactions were carried out as described in Materials and Methods. At the times indicated, reactions were stopped and RNA was purified and applied to a denaturing 8% polyacrylamide gel and analyzed by phosphoimaging. Length standards are indicated on the left.

### PAP-α and PAP-γ participate in pre-mRNA cleavage

The ability of the three canonical PAPs to participate in pre-mRNA cleavage was tested. Different variants of each enzyme were titrated in reactions containing the full complement of recombinant cleavage factors and the radiolabeled SV40 late substrate RNA (Schmidt et al. 2022) (**Fig. 4**). The inclusion of 3’dATP as a chain-terminating nucleotide suppressed polyadenylation and permitted the direct visualization of the upstream cleavage product. PAP-α elicited pre-mRNA cleavage, as reported before (Schmidt et al. 2022). The full-length enzyme purified from *E. coli* had the highest activity, but the catalytic domain and the full-length enzyme made in baculovirus-infected Sf21 cells were also active. The latter is phosphorylated, as judged by the effect of phosphatase treatment on its electrophoretic mobility (M. Schmidt, UK and EW, unpublished data), so the relatively weak activity may indicate that phosphorylation inhibits not only the polymerase activity (Colgan et al. 1996) but also cleavage activity. PAP-γ was also active in RNA cleavage, confirming the results of (Topalian et al. 2001). Again, the full-length enzyme from *E. coli* had the highest activity. In contrast, PAP-β from Sf21 cells or *E. coli* was inactive in cleavage, and the same was true for the catalytic domain (**Fig. 4**). The same enzyme preparations were active in polyadenylation assays, so inactivity in the cleavage assay was not due to general inactivation of the enzymes.

**Fig. 4.**
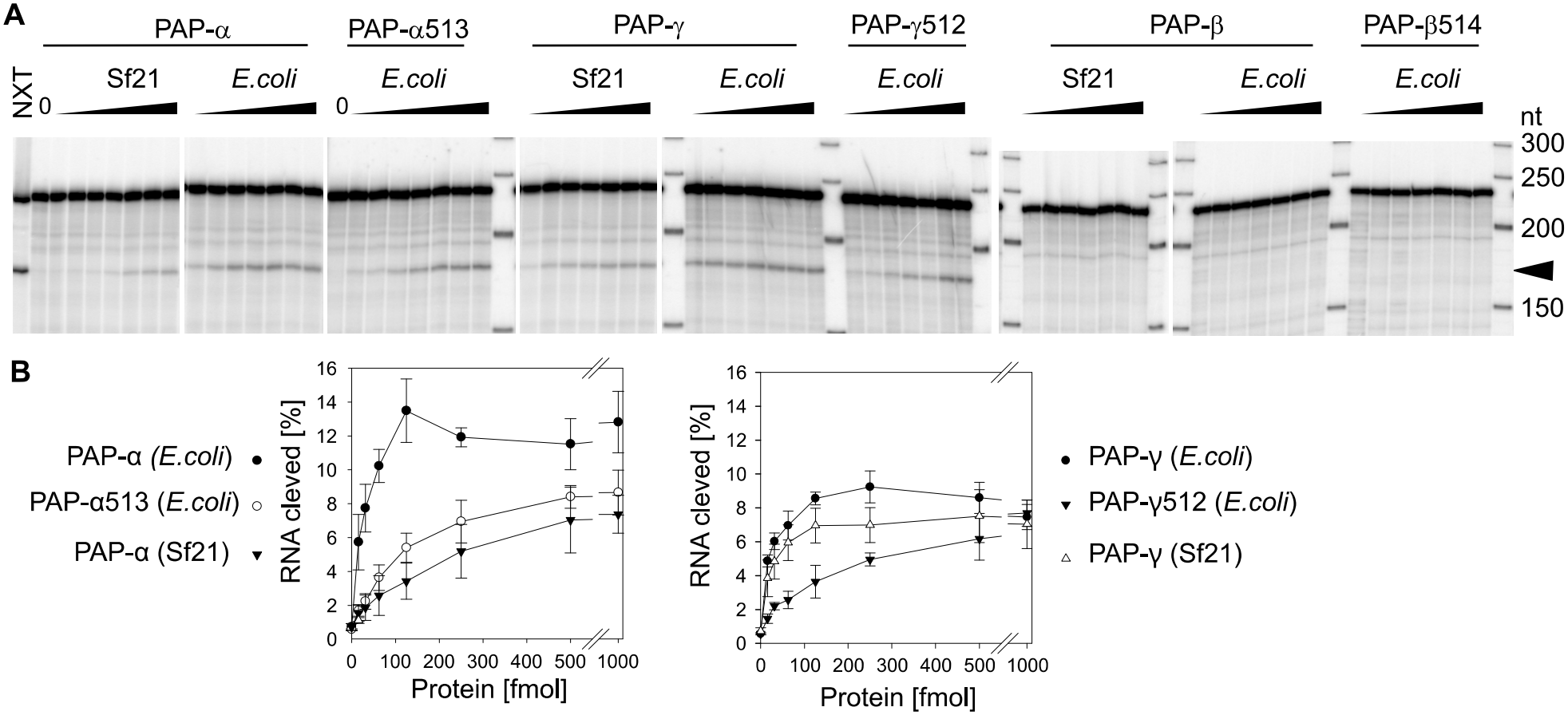
PAP-α and –γ are active in pre-mRNA cleavage, but PAP-β is not. (A) Reconstituted cleavage assays were performed with SV40late RNA as a substrate and with different canonical poly(A) polymerases. Full-length PAP-ɑ, –β, and –γ were purified from SF21 cells or *E. coli;* catalytic domains (C-terminally shortened versions) from *E. coli* only. All enzymes were titrated from 15.6 to 1000 fmol per reaction. Reactions without PAP (0) served as negative control. For details see Materials and Methods. (B) Average cleavage efficiencies and standard deviation of several experiments as in (A) (n=3). Due to the lack of cleavage activity with PAP-β the quantification was omitted

### TENT1 is a TUTase

TENT1, carrying an N-terminal His-Flag tag, was overexpressed in Sf21 cells and purified by three chromatographic steps (see Materials and Methods). A D216A/D218A double mutant, in which two side chains important for catalysis were mutated (Yamashita et al. 2017), was purified by the same procedure. Both preparations were close to electrophoretic homogeneity (**Fig. 5A**). Under conditions similar to those previously used to assay the U6 TUTase activity of TENT1 (see Material and Methods) (Trippe et al. 1998; Yamashita et al. 2017), the wild-type enzyme used [α-^32^P]-UTP as a substrate to radiolabel U6 RNA carrying 4 U residues at its 3’ end (U6-4 RNA). Inactivity of the mutant enzyme showed that the activity was due to TENT1 (**Fig. 5B**). TENT1 also used ATP to extend U6-4 RNA (**Figs. 5C, D**). Note that in these experiments TENT1 was used at 10 nM with UTP and 100 nM with ATP so that similar rates of incorporation were obtained (see also Legend to **Fig, 5**). Incorporation of UMP or AMP during a 15 min incubation was taken as the initial rate of the reaction (**Fig. 5C**). ATP or UTP concentrations were varied under these conditions, and rates of incorporation were normalized to the amounts of enzyme used. The resulting data could be fitted to the Michaelis-Menten equation and resulted in steady-state parameters of K_M_ = 36 +/-4 µM and k_cat_ = 0.135 s^-1^ for UTP and K_M_ = 1108 +/-83 µM and k_cat_ = 0.0068 s^-1^ for ATP (**Figs. 5C, D**). The ratio of the specificity constants (k_cat_/K_M_) was 625, indicating a strong preference of TENT1 for UTP. These results are in good quantitative agreement with the data of (Yamashita et al. 2017).

**Fig. 5.**
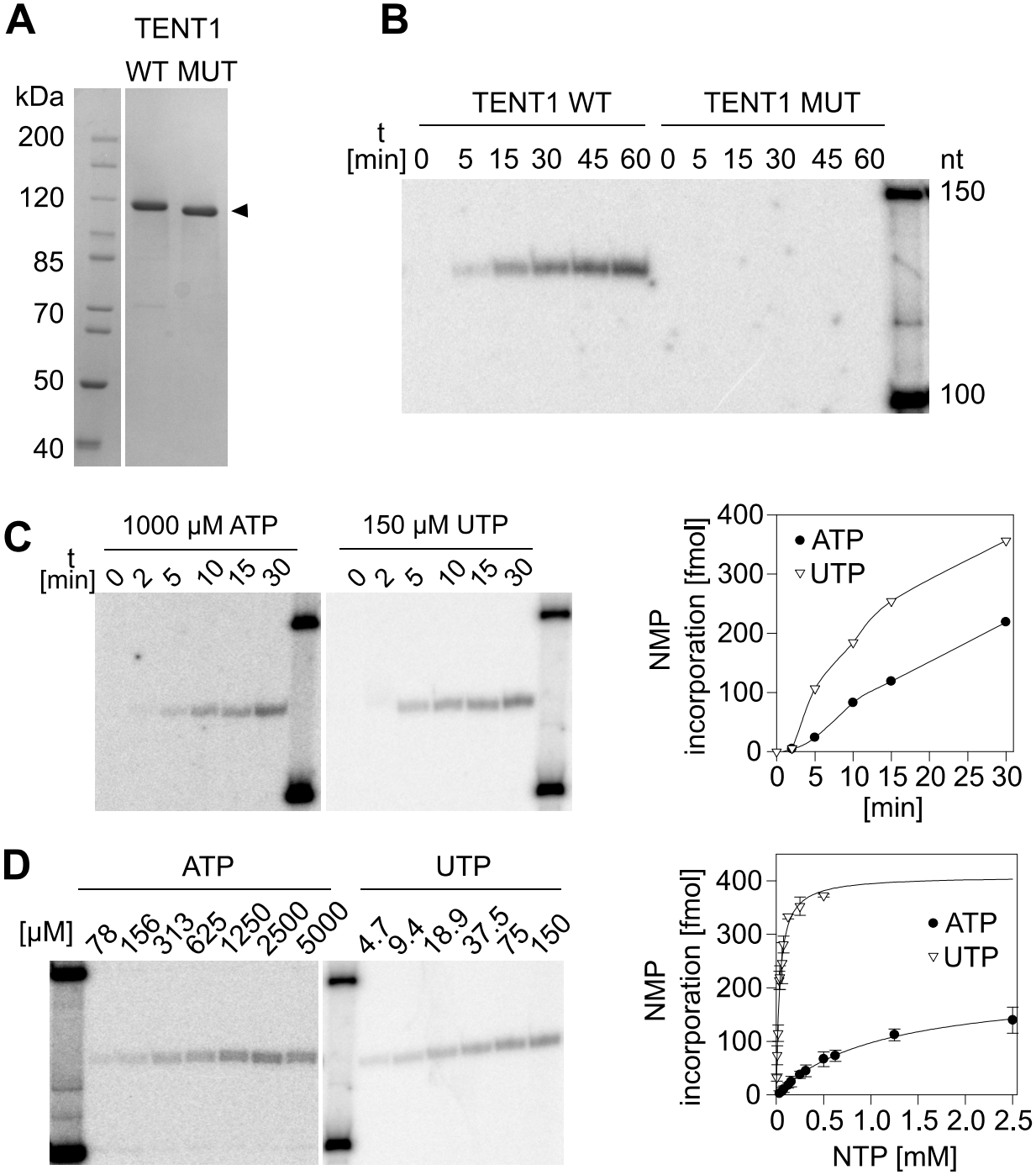
TENT1 is a TUTase. (A) Coomassie-stained SDS-polyacrylamide gel of human wildtype TENT1 and its double mutant (D216A/D218A), both purified from SF21 cells. (B) Kinetics of [^32^P]-UMP incorporation into unlabeled U6-U4 RNA by 10 nM TENT1 wildtype or mutant. (C) Representative time-courses of AMP or UMP incorporation into U6-U4 RNA. TENT1 was used at 10 nM with UTP and 100 nM with ATP so that similar rates of incorporation were obtained. (Left) Phosphoimaging analysis of denaturing gel showing labeled RNA. (Right) Quantification of the same experiment. Here and in D, the left panels show the raw gel images in which signal strength is affected by the different enzyme concentrations and different specific activities of the NPTs. Graphs on the right show molar incorporation, i. e. the data were corrected for specific activities of the NTPs. However, the data were not corrected for the different enzyme concentrations used, thus ATP incorporation per enzyme unit is overestimated tenfold relative to UTP incorporation. Kinetic constants reported in the text were calculated taking the enzyme concentrations into account. (D) Dependence of AMP or UMP incorporation on nucleotide concentration. Concentrations of [alpha-^32^P]-ATP or [alpha-^32^P]-UTP were varied over different ranges as indicated, and incorporation of radioactivity into U6-U4 RNA by 100 nM TENT1 (ATP) or 10 nM TENT1 (UTP) during a reaction time of 15 min was quantified. (Left) Phosphoimaging analysis of denaturing gel showing labeled RNA. (Right) Average incorporation and standard derivation in several independent experiments (n=3). Data were fitted to the Michaelis-Menten equation. All experiments in this figure were carried out under TUTase assay conditions.

The data in **Figs. 5C, D**, showing a strong preference for UTP, were obtained with the U6-4 RNA, the natural substrate for the TUTase activity of TENT1. Data showing a preference for ATP were obtained with other primer RNAs (Mellman et al. 2008). In order to reveal a potential change in nucleotide specificity induced by the RNA, U6-4 was compared with other RNAs (**Fig. 6A**). Most importantly, two U6 RNAs (U6-4 and U6-0, the latter lacking all terminal U residues) were compared with two sequences from the HO-1 mRNA (see Introduction): HO-1-UTR contained the last 124 nucleotides of the HO-1 3’ UTR followed by 115 nucleotides beyond the site of poly(A) addition, whereas HO-1pre was the corresponding ‘pre-cleaved’ RNA, ending at the site of poly(A) addition and thus representing the normal substrate for polyadenylation of this mRNA. All four 14mer homopolymers were also tested as well as several other sequences not suspected to be biologically relevant substrates for TENT1: SV40 3’ corresponds to the first 51 nucleotides of the downstream cleavage fragment of the SV40 late mRNA precursor (Sheets et al. 1987; Schmidt et al. 2022). L3pre-A_15_ has been described above (see discussion of **Fig. 4**). A 45mer of the sequence (UAGGGA)_5_A_15_, called UAGGGA for short, is a specific ligand for the hnRNP A1 protein (Ding et al. 1999) and was one of the standard substrates used for PAP assays of TENT1 in (Mellman et al. 2008). The assay was again carried out with unlabeled RNAs and either [α-^32^P]-UTP or [α-^32^P]-ATP, both at 0.5 mM. The short homopolymers and the UAGGGA substrate were not labeled to any significant extent in these assays. With all other RNAs, labeling with UTP was stronger than with ATP, even though the relatively high NTP concentration used (compare to K_M_ values reported above) tended to weaken the nucleotide specificity. Although U6-0 and U6-4 RNAs were among the better substrates, others were comparable. This seems at odds with previous reports of a high specificity of TENT1 for the U6 RNA (Trippe et al. 1998; Trippe et al. 2003; Trippe et al. 2006; Yamashita et al. 2017), but the lack of discrimination may be due to the high RNA concentration (0.5 µM) used here, exceeding the K_M_ for U6-4 by tenfold (Yamashita et al. 2017). We conclude that TENT1 prefers UTP over ATP as a substrate, both with U6– and with HO-1-related RNAs and with other substrates. The size and homogeneity of products showed that, under all conditions, incorporation was limited to a few nucleotides. (Note that L3pre-A_15_ tends to be heterogeneous to begin with). The formation of long poly(A) tails as reported by (Mellman et al. 2008) was never observed. Similar results were obtained when the concentration of TENT1 was varied: UTP was preferred with all three substrate RNAs and at all enzyme concentrations (**Fig. 6B**). At higher enzyme concentrations, slightly longer tails were generated, but only with UTP. Under these conditions, some RNA degradation also became apparent.

**Fig. 6.**
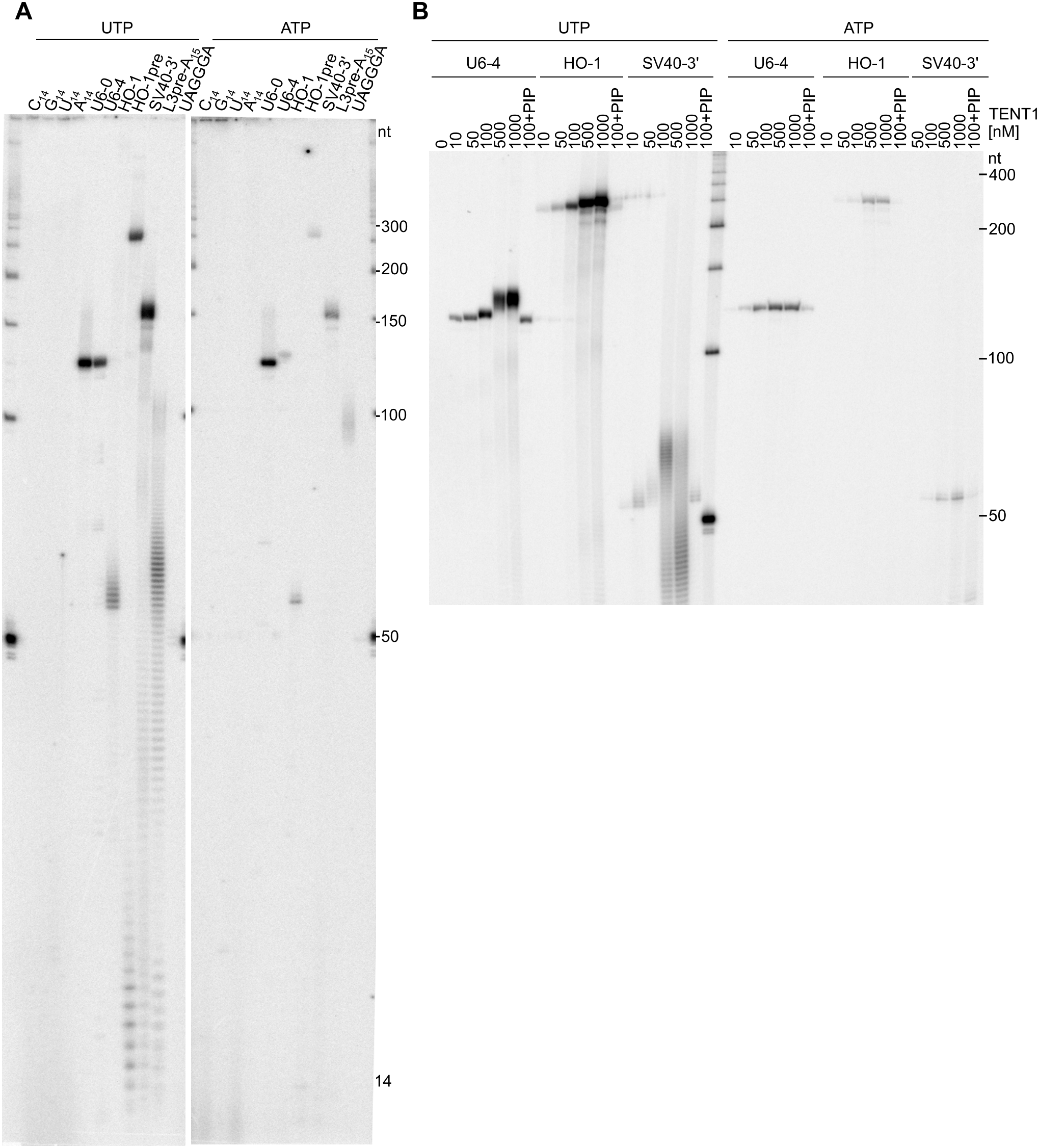
The preference of TENT1 for UTP is observed with different substrate RNAs. (A) AMP or UMP incorporation reactions were done under TUTase assay conditions with a 60 min incubation time and different substrate RNAs, which are described in the main text and Materials and Methods. The same concentrations of nucleotide (0.5 mM), substrate RNA (0.5 µM) and TENT1 (25 nM) were used in all reactions. The figure shows a phosphor image analysis of labeled RNAs separated on a denaturing gel. Size markers are indicated on the right. A band of labeled UAGGGA RNA, which did not become visible, would have been expected at a position corresponding to 46 nt. (B) Titrations of TENT1 from 0 to 1000 nM with three different substrate RNAs. Reactions containing 100 nM TENT1 were also supplemented with 50 μM PI(4,5)P2 as indicated. Either [alpha-^32^P]-ATP or [alpha-^32^P]-UTP were used at 0.5 mM. This is the phosphoimage of the radiolabeled RNA separated on a denaturing gel. Size markers are indicated on the right.

The experiments in **Figs. 5 and 6** were done under TUTase assay conditions, but experiments under PAP assay conditions (Trippe et al. 1998; Mellman et al. 2008) (see Materials and Methods) showed similar results: A preference for UTP over ATP and the addition of only a few nucleotides (**Supplemental Figure S1**, **Fig. 8 and data not shown**).

### A participation of TENT1 in pre-mRNA 3’ cleavage cannot be confirmed

The association of TENT1 with subunits of the pre-mRNA cleavage complex and the enzyme’s activity in RNA cleavage are supposedly increased by phosphorylation events induced by 2-tert-butylhydroquinone (tBHQ), which causes oxidative stress (Keum et al. 2006; Mellman et al. 2008). In order to examine a potential role of TENT1 in RNA cleavage, we overexpressed the His-Flag-tagged enzyme by lentiviral transduction of HEK293 cells. The cells were either treated with tBHQ or with solvent as a control. The enzyme was purified by IMAC followed by anion exchange chromatography (**Fig. 7A**). Independently of the use of tBHQ, no additional bands approaching stoichiometry were visible in the enzyme preparations, and western blotting failed to detect CPSF160, CPSF73, Fip1 or WDR33 (**data not shown**). Thus, the overexpression experiment did not provide evidence for an association of TENT1 with the pre-mRNA cleavage complex.

**Fig. 7.**
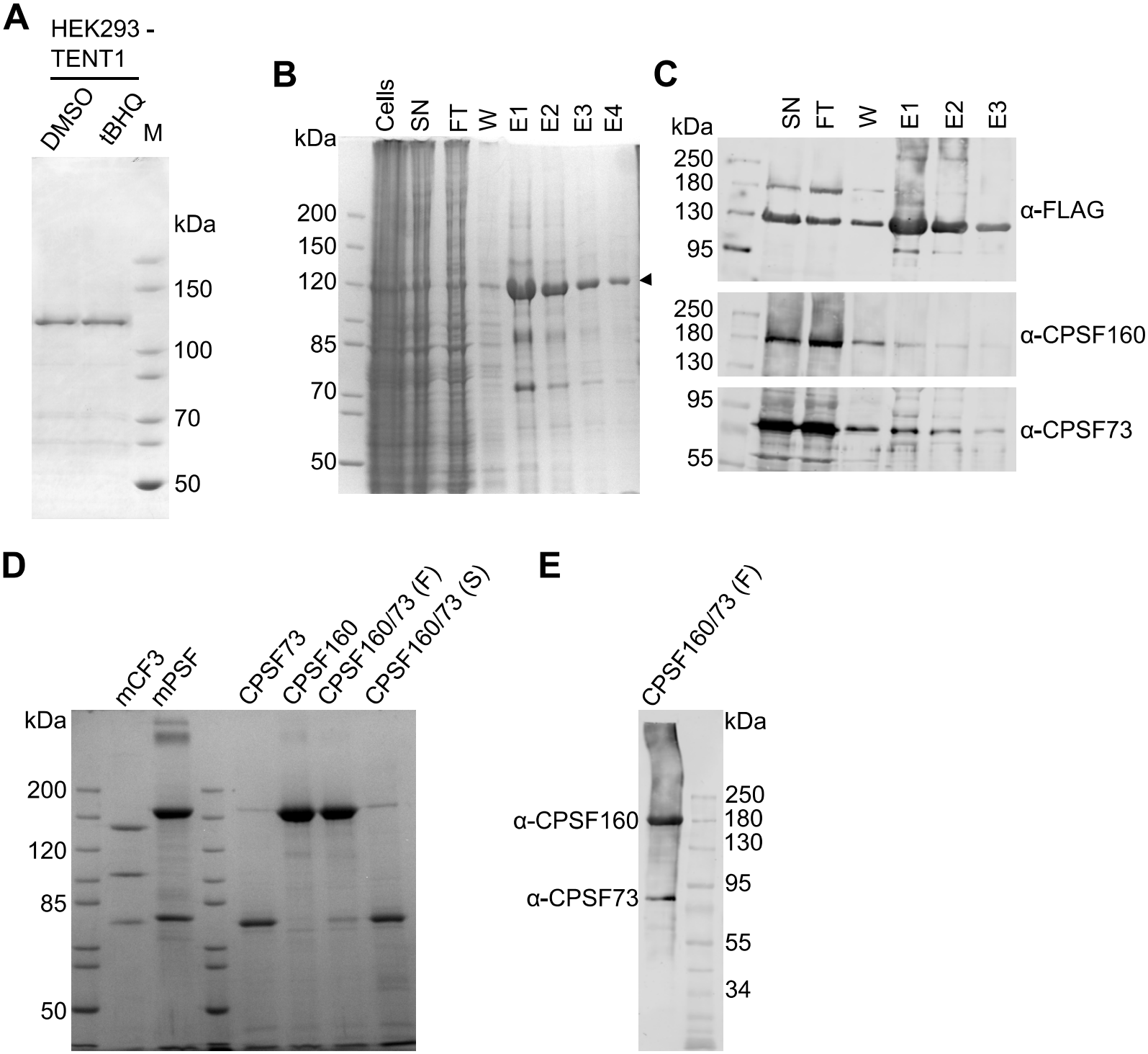
CPSF160, CPSF73 and TENT1 do not form a stable complex. (A) Coomassie-stained SDS-polyacrylamide gel with purified human TENT1 from stably expressing HEK293 cells. During expression, cells were treated with either tBHQ or DMSO as a control (see Materials and Methods for details). (B) His-FLAG-TENT1, FLAG-CPSF160 and Strep-CPSF73 were co-expressed in SF21 cells. Proteins were purified over Ni-NTA resin, separated by SDS-polyacrylamide gel electrophoresis and stained with Coomassie. The lanes contain total cell lysate, supernatant of the lysate after centrifugation, flow-through of the Ni-NTA column, wash, and four consecutive eluate fractions. The arrowhead indicates TENT1. (C) Western Blot of fractions used in (B). Antibodies against FLAG, CPSF160 and CPSF73 were used as indicated. Whereas TENT1 was enriched in the eluate, CPSF160 and CPSF73 were mostly present in the flow-through. The Coomassie-stained bands below TENT1 in (B) did not correspond in size to either CPSF160 or CPSF73. (D) Purification of FLAG-CPSF160 and Strep-CPSF73, expressed separately or together. FLAG-CPSF160 was purified on an anti-FLAG matrix, whereas Strep-CPSF73 was purified over Strep-Tactin Sepharose. The co-expressed complex was purified using either FLAG (F) or Strep (S) affinity resins. All preparations were purified over an additional anion exchange column (see Materials and Methods). The figure shows the peak fractions of the anion exchange columns, analyzed by SDS-polyacrylamide gel electrophoresis and Coomassie staining. For comparison, purified mPSF and mCF3 were also separated on the same gel. The faint additional band in the CPSF73 preparation probably represents some CPSF160 carried over from a previous purification of CPSF160 on the same column. The contamination does not compromise use of the CPSF73 preparation in the experiments performed here. (E) Western blot of FLAG-purified CPSF160/73 complex, using antibodies against CPSF160 and CPSF73, shows detectable amounts of both proteins.

**Fig. 8.**
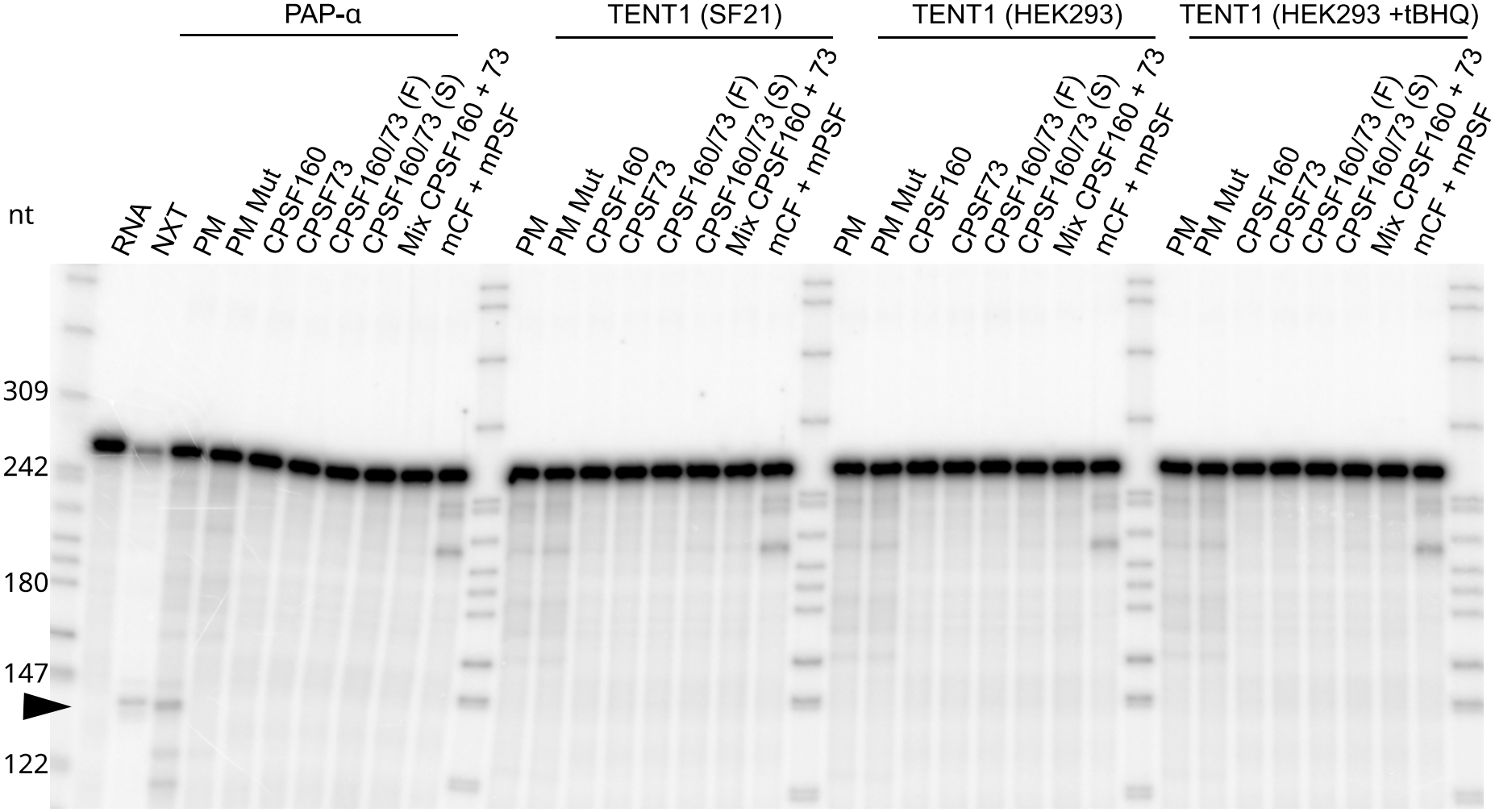
TENT1 does not reconstitute 3’ cleavage of HO-1 pre-mRNA, but canonical PAP does HO-1 RNA was processed in a reconstituted 3’-cleavage assay. In addition to PAP-α, human TENT1 either purified from SF21 cells or from stably expressing HEK293 cells, with or without tBHQ treatment, were used. The first lane besides the size marker (RNA) shows untreated HO-1 substrate RNA. The arrowhead indicates a band corresponding to the expected size of the HO-1 RNA 5’-cleavage product. This band was observed upon incubation of the RNA with HeLa cell nuclear extract (NXT) or with the canonical protein mix (PM) containing PAP-α. As a control, the same protein mix containing a CPSF73 subunit with a point mutation in the active site (PM Mut) did not produce this cleavage product, supporting its identification as the product of an authentic cleavage reaction. Substitution of TENT1 for PAP-α in the entire protein mix inactivated cleavage. For the description of additional individual reactions, see main text. Details of the reaction conditions are described in Materials and Methods.

In a second experiment, the three polypeptides reported to execute TENT1-dependent pre-mRNA cleavage, CPSF160, CPSF73 and TENT1 (Laishram and Anderson 2010), were co-expressed in Sf21 cells by means of baculovirus vectors. His-Flag-tagged TENT1 was purified by Ni-NTA chromatography. The main band in the eluate (**Fig. 7B**) was identified as TENT1 by blotting with an anti-Flag antibody (**Fig. 7C, D**). Flag-tagged CPSF160 was recognized in the same blot. Both this blot and a second blot with a CPSF160-specific antibody showed that CPSF160 was mostly present in the flowthrough and wash of the Ni-NTA column; only small amounts were carried over into the elution fractions containing TENT1 (**Fig. 7C**). Blotting with a CPSF73-specific antibody again showed that most of this polypeptide was present in flowthrough and wash, although carry-over into the eluate fractions was a bit more prominent (**Fig. 7C**). Whether the presence of small amounts of CPSF160 or CPSF73 in the eluate represents a specific but weak interaction of one or both CPSF subunits with TENT1 or a non-specific interaction with either TENT1 or the matrix is difficult to decide. Note that the additional Coomassie-stained bands in **Fig. 7B** do not match the molecular masses of the CPSF subunits and/or the distribution of the CPSF subunits visible in the western blot. Thus, although the experiment does not exclude a transient interaction between TENT1 and CPSF subunits, it argues against the formation of a stable stoichiometric complex.

Since no stoichiometric complex was obtained, Flag-CPSF160 and Strep-CPSF73 were also expressed individually or in combination in Sf21 cells. Flag affinity chromatography after co-expression, followed by anion exchange chromatography, resulted mostly in CPSF160, but with a detectable amount of CPSF73. Strep affinity chromatography showed the inverse result. Again, the data provide no evidence for the formation of a stable stoichiometric complex but do not exclude a transient interaction between the two CPSF subunits.

The protein preparations described were then used for pre-mRNA 3’ cleavage assays. The substrate was the HO-1 RNA (see above), reported to be a specific substrate for TENT1 (Laishram and Anderson 2010). As a control, incubation of this RNA with HeLa cell nuclear extract resulted in an RNA fragment of the size expected for the upstream cleavage product (**Fig. 8**, lane NXT). The same band was produced when the RNA was incubated with the complete mixture of cleavage factors including PAP-α (Schmidt et al. 2022) (lane PM). This band was the product of a specific processing reaction as it was not observed when the wild-type endonuclease CPSF73 was replaced by a catalytically dead point mutant (Schmidt et al. 2022) (**Fig. 8**, lane PM Mut). In additional reactions, PAP-α was combined with CPSF160 and/or CPSF73 from individual or combined expressions or the mixture of mCF and mPSF (= CPSF). As expected, none of these reactions resulted in pre-mRNA cleavage. Very similar results were obtained when PAP-α was replaced by PAP-γ: The product of a specific cleavage reaction was observed with the complete protein mix including WT CPSF73, but not with the mutant CPSF73 control or with any other combination of PAP-γ with CPSF subunits (**data not shown**). Importantly, substitution of PAP-α by TENT1 did not result in pre-mRNA cleavage under any condition tested, including its combination with CPSF160 and CPSF73 according to (Laishram and Anderson 2010), with mCF plus mPSF or with the complete mixture of cleavage factors. This negative result was obtained with TENT1 purified either from Sf21 cells or from HEK293 cells treated with tBHQ or not (**Fig. 8**). Thus, our results do not support the reported ability of TENT1 to bring about 3’ cleavage of the HO-1 RNA when combined with just CPSF160 and CPSF73 (Laishram and Anderson 2010). Moreover, the results do not support a role of TENT1 in pre-mRNA cleavage under any other condition tested, including the combination of TENT1 with the entire ‘canonical’ mix of cleavage factors minus PAP. In contrast, our results suggest that cleavage of HO-1 RNA is supported by canonical PAPs α or γ, which would compete with TENT1-dependent 3’ cleavage even if the latter did occur.

### Purified TENT1 is not stimulated by phosphoinositides

As mentioned above, the PAP activity of TENT1 has been reported to be stimulated by phosphatidylinositol 4,5-bisphosphate (PI(4,5)P_2_) (Mellman et al. 2008). We tested the effect of phosphoinositides both on the PAP and the TUTase activity of TENT1 using three different enzyme preparations: TENT1 from Sf21 cells and from stably expressing HEK293 cells with or without tBHQ treatment (see above). Transfer of radioactive NMPs from either [α-^32^P]-ATP or [α-^32^P]-UTP to unlabeled U6-4 RNA, pre-cleaved HO-1 RNA or UAGGGA RNA was examined by gel electrophoresis and phosphoimaging. The phosphoinositides added were (PI(4,5)P_2_) or, as a control, phosphatidylinositol 3,4,5-trisphosphate (PI(3,4,5)P_3_). The results (**Fig. 9**) showed PAP and TUTase activity with all three enzyme preparations. As before, UTP was preferred over ATP and the UAGGGA substrate was almost inert. Importantly, addition of either PI(4,5)P_2_ or PI(3,4,5)P_3_ did not enhance either TUTase or PAP activity with any of the three RNA substrates as compared to the water control. Similar results were observed using TUTase assay conditions (**Supplemental Figure S2**).

**Figure 9.**
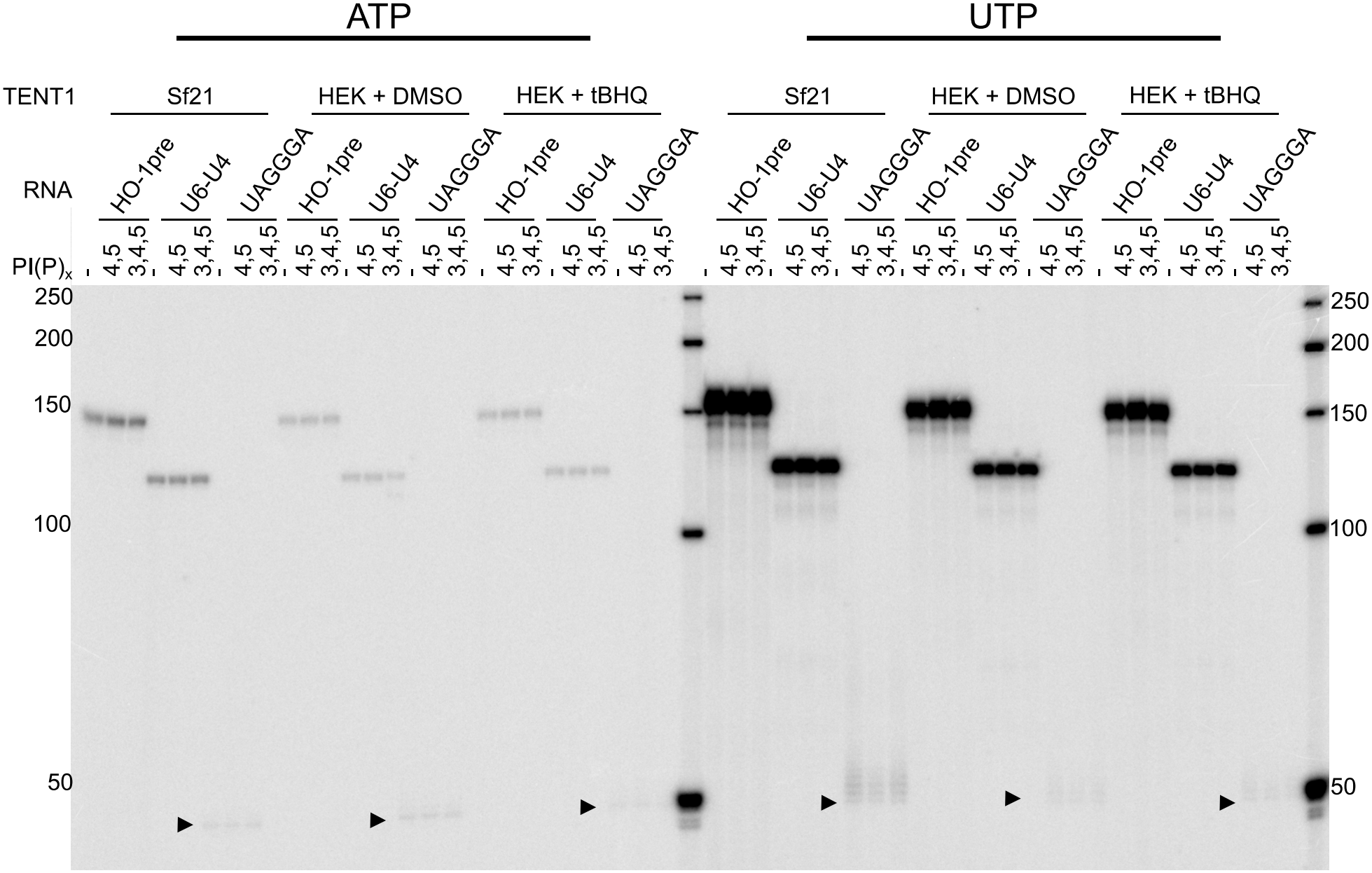
Phosphoinositides have no effect on the activity of purified TENT1 The incorporation of ^32^P-labelled AMP or UMP from the respective triphosphates (0.5 mM each) into the unlabelled substrate RNAs HO-1pre, U6-U4 or UAG (0.5 µM each) by human TENT1 (25 nM) was assayed. The enzyme was purified either from Sf21 or stably expressing HEK cells treated with tBHQ or DMSO (solvent control). Reactions were carried out under TENT1-PAP assay conditions (see Material and Methods). A potential TENT1 stimulation by phosphatidylinositol phosphates was tested by the addition of 50 µM PI(4,5)P_2_ (abbreviated 4,5) or, as negative controls, 50µM PI(3,4,5)P_3_ (abbreviated 3, 4, 5) or none (-) as indicated. Arrowheads indicate the weakly labeled band of UAGGGA RNA. This is the phosphoimage of radiolabelled RNAs separated by denaturing polyacrylamide gel electrophoresis.

## Discussion

We have examined the ability of various enzymes to provide PAP function in 3’-processing of mammalian pre-mRNAs, including the function in pre-mRNA cleavage. All three canonical PAPs, PAP-α, PAP-β and PAP-γ, had poly(A) polymerase activity, although they strongly differed in efficiency, PAP-γ being the most active enzyme in terms of k_cat_/K_M_ and PAP-β the weakest. All three enzymes also functionally interacted with the two known specificity factors for pre-mRNA polyadenylation, mPSF and PABPN1, although the effect of PABPN1 on PAP-γ was modest. In contrast, TENT1, a member of the family of non-canonical PAPs or terminal nucleotidyl transferases, had weak PAP activity and was much more efficient as a terminal uridylyl transferase. In contrast to previous claims in the literature, no activity of TENT1 in pre-mRNA cleavage was observed. Likewise, a reported stimulation of TENT1 polymerase activity by phosphoinositides could not be confirmed.

The reconstituted *in vitro* system for pre-mRNA 3’ processing that was used here requires the presence, but not the catalytic activity, of PAP for the first step of the reaction, RNA cleavage (Schmidt et al. 2022). In contrast, a different reconstitution system cleaves the pre-mRNA in a PAP-independent manner (Boreikaite et al. 2022). PAP dependence of cleavage appears to us to be the biologically more relevant situation, mostly because fractionation of nuclear extract, containing the full complement of processing factors as close to their *in vivo* states as possible, identified PAP as an essential factor for RNA cleavage (Takagaki et al. 1988; Christofori and Keller 1989). Presumably the incorporation of PAP promotes the formation of an active cleavage complex. The presence of PAP in the complex insures the rapid transition from cleavage to polyadenylation and thus the protection of a potentially vulnerable RNA 3’ end.

Both PAP-α and PAP-γ were able to support pre-mRNA cleavage with similar efficiencies. This agrees with earlier experiments using partially purified factors (Kyriakopoulou et al. 2001; Topalian et al. 2001), with the presence of PAP-γ in purified processing complexes (Shi et al. 2009) and with the high conservation of the catalytic cores of the enzymes (Kyriakopoulou et al. 2001; Yang et al. 2014), which were sufficient for cleavage activity. Both PAP-α and PAP-γ also functioned in mPSF-dependent polyadenylation, likely using similar protein-protein contacts as in RNA cleavage, which also depends on mPSF. Whereas the activities of both PAP-α and PAP-γ were enhanced by PABPN1, the effect on PAP-γ was much weaker than on PAP-α. At the same time, the intrinsic activity of PAP-γ was much higher due to an increased affinity for the RNA primer. Still, when the two PAPs were compared in reactions containing both mPSF and PABPN1, the length distributions of products were fairly similar. This is consistent with a model of poly(A) tail length control that we have suggested (Kuhn et al. 2009). The model posits that processive tail elongation is terminated by PABPN1 forming a tail-length-dependent structure (Keller et al. 2000) that interrupts the PAP-mPSF contact (Kuhn et al. 2009). Such a mechanism would function with any mPSF-dependent PAP. Both PAP-α and PAP-γ are expressed in most human cells (Topalian et al. 2001).

Knock-down experiments indicate that both PAPs contribute to pre-mRNA processing *in vivo*, with PAP-α playing a bigger role (Li et al. 2017). It is possible that multiple PAPs are biologically required because some mRNAs are polyadenylated specifically by one enzyme or the other, as reported for plants (Vi et al. 2013). However, nuclear polyadenylation of pre-mRNAs is not the only *raison d’être* for PAP-γ: By activity-guided purification from cells, the enzyme was discovered as being responsible for adenylation of the SRP-RNA (Perumal et al. 2001), potentially as the active ingredient of a larger protein complex providing specificity. Also, both PAP-α and PAP-γ are involved in a pathway of nuclear RNA surveillance that depends on hyperadenylation of RNAs that are then degraded by the nuclear exosome (Bresson and Conrad 2013; Bresson et al. 2015). In this context, it is specifically PAP-γ that associates with the poly(A) tail exosome targeting (PAXT) connection (Contreras et al. 2023). Thus, the recruitment of canonical PAPs to specific substrates by association with specificity factors is not limited to mPSF and mRNA precursors. The association of specific members of the PAP family with different specificity factors may provide a justification for the existence of several family members.

The activity of PAP-β was enhanced by mPSF, and the sequence similarity to PAP-α is even higher for PAP-β than for PAP-γ (Topalian et al. 2001; Yang et al. 2014). Thus, an incorporation of the enzyme into the cleavage complex would seem likely. Nevertheless, PAP-β was unable to function in pre-mRNA cleavage. This apparent inactivity has to be taken with some caution as the reconstituted reaction has low cleavage efficiency and thus may not be sufficiently sensitive for the detection of weak cleavage activity. PAP activity is not necessary for RNA cleavage (Schmidt et al. 2022), so the inactivity of PAP-β in cleavage is not due to its poor PAP activity. The cytoplasmic localization of PAP-β suggests that the enzyme indeed plays no role in nuclear pre-mRNA processing *in vivo*. Polyadenylation activity of PAP-β is essential for the enzyme’s *in vivo* function in spermatogenesis (Kashiwabara et al. 2002; Zhuang et al. 2004; Kashiwabara et al. 2016). As the intrinsic activity of PAP-β is low due to its RNA affinity being even lower than that of PAP-α, the existence of another regulatory factor is likely. A plausible candidate, PABPC3, was tested but proved inactive in our hands.

The non-canonical PAP TENT1 (Star-PAP) has been reported to substitute for canonical PAPs in the processing of specific mRNAs. Moreover, a role of TENT1 in the selection of substrate RNAs for 3’ processing by cleavage and polyadenylation was proposed (Mellman et al. 2008; Laishram and Anderson 2010). Such a function would be quite unexpected, given that canonical PAP is not selective for specific RNAs, attaining its sequence specificity only through recruitment by mPSF and PABPN1. However, there are more serious concerns about the proposed role of TENT1 in 3’ processing and in particular about the claim that TENT1, CPSF160 and CPSF73 are sufficient for specific cleavage of HO-1 and other pre-mRNAs. (1) The crystal structure of TENT1 provided structural evidence for preferred binding of UTP rather than ATP, and quantitative steady-state kinetic data showed a 700fold preference of TENT1 for UTP over ATP, supporting a role of the enzyme as a TUTase, not PAP (Yamashita et al. 2017). (2) As seen in a cryo-EM structure, the interaction of mCF with mPSF subunits CPSF160 and WDR33 is mediated by CPSF100, not CPSF73. Mutation of the interacting region in CPSF100 abolishes the interaction with mPSF (Zhang et al. 2020). Thus, an interaction of CPSF73 with CPSF160 is not supported by the structural data available. (3) Most importantly, 3’ cleavage of the HO-1 substrate RNA was reported to be dependent on the AAUAAA polyadenylation signal both in nuclear extract and in the reaction reconstituted with Star-PAP, CPSF160 and CPSF73 (Laishram and Anderson 2010). However, none of the three proteins accounts for AAUAAA recognition. At the time when the data were published, CPSF160 was thought to be responsible for AAUAAA recognition. However, it is now known that this sequence is recognized by WDR33 and CPSF30 (Chan et al. 2014; Schonemann et al. 2014), which were not present in the reconstituted system.

The data reported here confirm that TENT1 prefers UTP over ATP with several different substrate RNAs and under different conditions. The HO-1 pre-mRNA, reported to be cleaved in a TENT1-dependent manner (Laishram and Anderson 2010), was cleaved in reactions reconstituted with the standard set of recombinant 3’ processing factors, including PAP-α or PAP-γ. Substitution of the canonical PAPs by TENT1 inactivated the cleavage reaction. Similarly, a combination of TENT1 with CPSF160 and CPSF73 did not result in pre-mRNA cleavage. These negative results were observed with TENT1 purified from different expression systems and from cells experiencing oxidative stress or not. Our results, combined with the considerations discussed above, suggest that the model of TENT1-dependent pre-mRNA cleavage is unlikely to be correct.

We have also been unable to confirm the reported stimulation of TENT1 activity by PI(4,5)P_2_. While the commercial preparation of PI(4,5)P_2_ used in our experiments was analyzed to be 99% pure by the supplier, we did not have a positive control for any biological activity of the compound. Therefore, the lack of an effect of PI(4,5)P_2_ on TENT1 activity has to be taken with a grain of salt.

## MATERIALS AND METHODS

### Cloning procedures

DNA oligonucleotides were from Eurofins or Invitrogen and are listed in **Supplemental Table 4**. Ligation-dependent cloning was done with enzymes from New England Biolabs (NEB) using standard procedures. Reverse transcription of human 3’ UTRs or ORFs was carried out with purified total RNA from HEK293 cells as described (Schonemann et al. 2014). New flanking restrictions sites were introduced by PCR using proof-reading polymerases (Pwo from Peqlab/VWR or Q5 from NEB) and appropriate DNA primers. Point mutations were introduced by the QuikChange protocol provided by Agilent. All constructs generated with the help of enzymatic *in vitro* DNA synthesis steps were verified by DNA sequencing (Eurofins).

### RNAs

The following RNAs were made by run-off transcription from appropriate plasmids based on the pSP64 vector: SV40 late (Schafer et al. 2018) contains the SV40 late polyadenylation site. L3pre-A_15_ (Christofori and Keller 1989; Kerwitz et al. 2003) contains the sequences upstream of the adenovirus L3 polyadenylation site, including the AAUAAA signal, followed by 15 adenosine residues. The RNA thus represents a cleaved and oligoadenylated intermediate in the 3’ processing reaction. U6-0 and U6-4 RNA (Yamashita et al. 2017) correspond to the U6 snRNA, including 12 nt irrelevant sequence upstream. They differ by the number of terminal U residues they carry, either none or 4. U6 sequences were amplified from HEK293 cDNA using the oligonucleotides given in **Supplemental Table 4** and subcloned into BamHI/HindIII-sites of pSP64. For run-off transcription, the resulting plasmids pSP64-U6-0 and –U6-4 were linearized by AlwI and DraI, respectively. The 3’ UTR region of HO-1 (Laishram and Anderson 2010) was amplified from human cDNA using nested PCR primers given in **Supplemental Table 4,** which also introduced restriction sites. The BamHI/HindIII-digested HO-1 3’-UTR fragment was inserted into pSP64. The resulting transcript contains 10 nt vector sequence followed by 124 nt upstream and 115 nt downstream of the HO-1 poly(A) site. The HO-1Δ version, carrying a mutated AAgAAA polyadenylation signal, was made by site directed mutagenesis. HO-1 templates were linearized for run-off transcription by BamHI or generated by PCR for the ‘precleaved’ variant (for primers see **Supplemental Table 4**). Please note that we used the major cleavage site annotated in NM_002133.3, which is six nucleotides downstream of the cleavage site given in Supplemental Figure S2 of (Laishram and Anderson 2010). RNA synthesis by run-off transcription was done as described using SP6 RNA polymerase (Schafer et al. 2018; Schmidt et al. 2022).

RNAs rC_14_, rG_14_, rU_14_, rA_14_, and rA_46_ were chemically synthesized (biomers.net). The following RNAs were also synthesized: UAGGGA is a 45mer with the sequence (UAGGGA)_5_A_15_ (Mellman et al. 2008), and SV40-3’ (Schmidt et al. 2022) corresponds to the 51 nt downstream of the SV40 late cleavage site (Sheets et al. 1987).

### Protein expression clones

pUK-PAP-α and pUK-PAP-α513 for expression of his-tagged full-length PAP-α or its N-terminal catalytic domain have been described (Kerwitz et al. 2003). The plasmid pLIB-PAP-α for baculovirus-mediated expression of the full-length enzyme in insect cells was made by Gibson assembly (NEB) following the procedures described in (Weissmann et al. 2016); (Weissmann and Peters 2018).

pFASTBAC-HT-PAPOLB for baculovirus-dependent expression of His-TEV-tagged PAP-β in SF21 cells was from Genscript Biotech. For bacterial expression of the N-terminal catalytic domain (PAP-β514), the SalI/XhoI-fragment of pFASTBAC-HT-PAPOLB was subcloned into the plasmid pET28-PAP-γ512 (see below) opened by the same restriction enzymes, so that the full-length PAP-β ORF replaced the PAP-γ ORF. A shortened fragment encoding PAP-β514 was amplified from pFASTBAC-HT-PAPOLB by PCR using a forward vector primer and the reverse primer 837 (**Supplemental Table 4**), which contains a stop codon at the desired position. The digested PCR product was used to replace the HindIII/XhoI fragment of pET28-PAP-β. The PAP-β ORF was also subcloned into pETSumoadapt (Bosse-

Doenecke et al. 2008) for production of a SUMO-PAP-β fusion. For this purpose, the annealed oligonucleotides 854/855 (**Supplemental Table 4**) were ligated into the BsaI/NotI-opened vector, thereby adding a unique SalI site that allowed insertion of the SalI/XhoI fragment of pFASTBAC-HT-PAPOLB.

pFASTBAC-HT-PAPOLG for baculovirus-dependent expression of PAP-γ in SF21 cells was also from Genscript Biotech. For bacterial expression of PAP-γ with a short His-tag (**Supplemental Table 3**), a NcoI/XhoI-fragment of pFASTBAC-HT-PAPOLG containing the ORF was inserted into the corresponding sites of pET28a. Substitution of the NcoI/SalI-region in this construct by the annealed oligonucleotides 829/830 (**Supplemental Table 4**) produced pET28-PAP-γ encoding the his-tagged enzyme. For the synthesis of his-tagged PAP-γ512 in *E. coli*, the reading frame was amplified with the reverse primer 833 carrying a stop codon at amino acid position 513. A NdeI/XhoI fragment of pET28-PAP-γ was then substituted by the NdeI/XhoI-digested PCR fragment.

The pRSET-TENT1 construct was a kind gift of Georges Martin and Walter Keller (Biozentrum, University of Basel). A His-Flag-tag (HF-tag) was inserted in-frame into the BglII/KpnI-opened plasmid using the oligonucleotides 486/487 (**Supplemental Table 4**). The BglII/EcoRI fragment of HF-TENT1 was further subcloned into BamHI/EcoRI-opened plasmid pFL (Fitzgerald et al. 2006) for baculoviral expression in insect cells. Site-directed mutagenesis was used to introduce the D216A,D218A amino acid substitutions for inactivation of TENT1. For generation of a HEK293 cell line expressing His-Flag-tagged TENT1, the ORF was subcloned into the XbaI/NotI-sites of the pLVx-Puro vector (Takara Bio). This construct was then used for lentivirus-mediated stable transformation of HEK293 cells. For this purpose, Lenti-X 293T cells (Takara Bio) were cotransfected with the packaging plasmids psPAX2 and pMD2.G and the plasmid pLVX-HF-TENT1 also carrying a puromycin resistance marker. Lentiviral supernatants were collected 24 and 48h after transfection. Cells were transduced for 72h and selected with puromycin.

Expression clones for canonical 3’-processing factors have been described (Schmidt et al. 2022). pSPL-Flag-CPSF1 and pFBDM-StrepII-CPSF3 were also taken from (Schmidt et al. 2022) and used for BACmid-generation of pBAC-FlagCPSF1, pBAC-YFP-StrepCPSF3 and pBAC-FlagCPSF1-StrepCPSF3.

Accession numbers of the ORFs used in this study are listed in **Supplemental Table 2.** The resulting amino acid sequences of all expression constructs used in this study are described in **Supplemental Table 3**.

### Protein expression

Plasmids and protocols for baculovirus-mediated expression in SF21 cells have been described (Fitzgerald et al. 2006; Bieniossek et al. 2008; Weissmann et al. 2016; Weissmann and Peters 2018). Virus propagation and handling of Sf21 insect cells for protein expression were as described (Schafer et al. 2018; Schmidt et al. 2022).

HEK 293 cells were grown in DMEM GlutaMax (Invitrogen) supplemented with 10% FCS (FCS Superior, Biochrome KG) and 1% penicillin/streptomycin solution (Invitrogen) at 37°C with 5% CO_2_. For Flag-TENT1 expression, the stably expressing HEK293 cells were grown on 15 cm plates to about 80% confluency, then tertiary butylhydroquinone (tBHQ, Sigma-Aldrich) in DMSO (final concentration of tBHQ 100 µM) or DMSO alone were added. After 4 h treatment at 37°C the cells were harvested, washed with PBS, frozen in liquid nitrogen and stored at –80°C.

For bacterial expression of canonical PAPs and their variants, the plasmid constructs were transformed into *E. coli* BL21 codon plus (DE3). Bacteria were grown at 37°C, but usually shifted to a lower temperature before induction with 0.4 – 1 mM isopropyl β-D-thiogalactopyranoside (Peqlab, VWR). Incubation was then continued overnight at the reduced temperature, 25°C for truncated PAP versions and full-length PAP-α and –γ and 20°C for SUMO-tagged PAP-β. Bacteria were harvested by centrifugation, frozen in liquid nitrogen and stored at –80°C.

### Protein purification

Ni-NTA agarose was from Qiagen, anti-Flag M2 agarose from Sigma and Strep-Tactin-Sepharose from IBA. All other columns were from Cytiva. All protein purifications were done under refrigeration (4-8°C). IMAC and anti-Flag– and Strep-Tactin-affinity purifications were carried out by gravity flow or centrifugation. All other chromatography steps were performed with an Äkta chromatography system (Cytiva). Purified proteins were frozen in liquid nitrogen and stored at –80°C. Protein concentrations of proteins judged to be pure by Coomassie-stained SDS-polyacrylamide gels were quantified using the absorption at 280 nm and the calculated extinction coefficient (SnapGene 4.2). Concentrations of proteins with visible contaminations were determined densitometrically (ImageQuant 5.2) by comparison to BSA standards on Coomassie-stained SDS-polyacrylamide gels.

Cleavage factors were prepared as described (Schmidt et al. 2022). SF21 cells expressing Flag-CPSF160, Strep-CPSF73 or both (0.8 L culture volume each) were lysed as described for HF-TENT1 (see below). Flag-CPSF160 and Flag-CPSF160/CPSF73 were enriched by Flag affinity purification. For these preparations, DTT was left out from the lysis buffer. Anti-Flag M2 agarose was pretreated according to the supplier’s protocol (Sigma-Aldrich) and then incubated with the lysate for 2 h at 8°C, washed with lysis buffer and eluted with buffer containing 0.15 g/L Flag peptide (Sigma). For the purification of Strep-CPSF73 and CPSF160/Strep-CPSF73, cell lysis was done as above with 1 mM DTT in the lysis buffer. The cleared lysates were applied to Streptactin-Sepharose beads for 2 h at 8°C. After washing, bound proteins were eluted with 2.5 mM desthiobiotin in Strep-buffer (50 mM HEPES-KOH pH 8.0, 250 mM KCl, 10% (w/v) sucrose, 2 µg/ml pepstatin, 2 µg/ml leupeptin, 0.2 mM AEBSF, 1 mM DTT). Flag-CPSF160, Strep-CPSF73 and both CPSF160/CPSF73 preparations were then applied to 1 ml CaptoQ columns. For this purpose, the eluted proteins were diluted with salt-less lysis buffer containing 50 mM Tris-HCl pH 8.0 instead of HEPES to a final KCl concentration of 125 mM. Columns were washed with the same buffer and step-eluted with 0.3, 0.5 and 1 M KCl in the same buffer.

PAP-α, PAP-α 513 and PABPN1 produced in *E. coli* were prepared as described (Kuhn et al. 2009). For the purification of PAP-β and –γ and their variants from overproducing bacteria, cells were disrupted in buffer A (20 mM Tris-HCl pH 8.0, 300 mM KCl, 10 % glycerol, 1 mM DTT, 1 mM PMSF, 1 µg/ml pepstatin, 1 µg/ml leupeptin) with a Constant Systems cell disruptor. Lysates were centrifuged for 30 min at 20,000 g and adjusted to pH 8.0 at 8°C with KOH. Binding to NiNTA resin was done for at least 1 h or overnight at 8°C. After extensive washing with buffer A containing 10 mM imidazole, the PAPs were eluted with buffer A containing 250 mM imidazole. PAP-containing fractions were pooled, dialysed against Q-buffer (50 mM Tris-HCl pH 8.0, 50 – 100 mM KCl, 10 % glycerol, 1 mM DTT) and applied to a Resource Q column, which was eluted by a salt gradient to 500 mM KCl. Some preparations were purified over an additional heparin column: Fractions containing the protein of interest were adjusted to 100 mM KCl in heparin buffer (20 mM HEPES-KOH pH 8.0, 10% (w/v) sucrose, 2 µg/ml leupeptin, 2 µg/ml pepstatin, 0.2 mM AEBSF, 1 mM DTT) by either dialysis or dilution and loaded onto a 1 ml HiTrap heparin column, which was eluted by a gradient to 0.5 M KCl. SUMO-tagged PAP-β was also purified by IMAC as above. The SUMO-tag was then cleaved off by dialysis overnight against Q-buffer containing homemade SUMO protease, and the preparation was re-applied to NiNTA beads. The flowthrough containing cleaved untagged PAP-β was then applied to a final ResourceQ column.

A first set of full-length PAP-β and –γ and the corresponding truncated variants expressed in *E. coli* were made with some deviations to the procedures described above: Glycerol was replaced by 10% sucrose in all buffers, and all proteins were purified by IMAC, ResourceQ and heparin column chromatography. Due to the fact that these proteins lost activity during storage and/or freezing/thawing cycles, PAP-β and –γ preparations were repeated using 10% (v/v) glycerol, which was also used for all PAP-α preparations.

Canonical human PAPs expressed in SF21 cells were purified in IMAC-buffer (50 mM Tris-HCl pH 8.0, 10% (w/v) sucrose, 2 µg/ml leupeptin, 2 µg/ml pepstatin, 0.2 mM AEBSF and 2 mM DTT) containing 200 mM KCl following the procedures described for HF-TENT1 below. NiNTA eluates were dialysed against IMAC-buffer with 50 mM KCl and applied to a MonoQ column. The column was developed with a gradient to 500 mM KCl in IMAC-buffer. PAP-containing fractions were dialysed against heparin buffer with 50 mM KCl and further purified on a 1 ml HiTrap heparin column.

His-Flag-TENT1 was purified from lentivirally transduced HEK293 cells harvested from plates treated with tBHq (50 plates, 100 mm diameter) or not (31 plates). The cells were lysed in lysis buffer (50 mM Tris-HCl, pH 8.0, 200 mM KCl, 10% (w/v) sucrose, 1 mM DTT) with 10 mM imidazole and protease inhibitors (1 mM PMSF, 1 µg/ml leupeptin, 1 µg/ml pepstatin) by sonication with a Branson sonifier with micro tip (5x 10-20 pulses). The cleared lysate was adjusted to pH 8.0 at 8°C for NiNTA-Agarose binding. After mixing with the resin and 1.5 h incubation at 8°C, the NiNTA-bound HF-TENT1 was extensively washed and then eluted with lysis buffer containing 250 mM imidazole. TENT1-containing fractions were pooled and dialysed against RQ-buffer (50 mM Tris-HCl pH 8.0, 10% sucrose, 1 mM DTT, 1 mM PMSF, 1 µg/ml leupeptin, 1 µg/ml pepstatin) with 100 mM KCl and applied to a 1 ml ResourceQ-column, which was eluted by a salt gradient up to 500 mM KCl in RQ buffer.

The IMAC purification of HF-TENT1 from baculovirus-infected Sf21 cells was done as described for HEK293 cells, but with 300 mM KCl in the lysis buffer. The HF-TENT1-containing IMAC eluates were dialyzed against heparin buffer (see above) with 100 mM KCl and applied to a 1 ml HiTrap heparin column, which was developed by a gradient up to 0.5 M KCl followed by a 1 M KCl step, both in heparin buffer. After ultrafiltration with Amicon 30k devices (Merck Millipore), the concentrated TENT1 eluate was applied to a final Superose 6 (10/30) size exclusion column in heparin buffer containing 250 mM KCl.

### Polyadenylation assays

Elongation of an A_46_ RNA primer by canonical poly(A) polymerases was measured by incorporation of [α-^32^P]-AMP as described before (Kuhn et al. 2017) except that tRNA was omitted from the reaction mix. Slightly different salt contributions from protein preparations were ignored. Specifically, 20 µL reactions containing 5 nM (100 fmol) PAP-α or –γ or 25 nM (500 fmol) PAP-β in specific polyadenylation buffer (25 mM HEPES pH 8.0, 50 mM KCl, 2 mM MgCl_2_, 10% glycerol, 0.05 mM EDTA, 1 mM DTT, 0.4 g/L methylated BSA, 0.01% NP40, 2% PEG 6000) were assembled on ice. Up to 50 µM of A_46_ or up to 0.3 µM of A_46_ in a complex with PABPN1 were included. PABPN1-containing reactions used a 1:3 stoichiometric ratio of A_46_ to PABPN1 based on the assumption that one PABPN1 covers approximately 15 adenylate residues (Meyer et al. 2002) (UK, unpublished observations). After 5 minutes pre-incubation at 37°C, reactions were started by the addition of 0.5 mM [α-^32^P]-ATP (roughly 1 µCi/reaction) and then continued for up to 30 minutes. Reactions were stopped by the addition of 5 µL 20 mM EDTA and cooled on ice. The incorporated radioactivity was measured by DEAE paper absorption and scintillation counting (Stayton and Kornberg 1983). Molar nucleotide incorporation was calculated from the experimentally determined specific activity of ATP. V_max_ and K_M_ values were determined for each assay by a hyperbolic two parameter fit (f = a*x/(b+x)) using SigmaPlot 15 (Inpixion GmbH). Values given in Table 1 were averaged from several independent assays, and the standard deviations were calculated.

These experiments had several limitations: (1) The stimulatory effect of PABPN1 is optimal when the primer is saturated with the protein. Due to elongation of the primer, the ratio of primer to PAPBN1 changes in the course of the reaction, sometimes significantly, so that incorporation becomes non-linear with time. Even in the absence of PABPN1, the standard incubation time of 30 min turned out to be beyond the linear range in some assays. Therefore, the experiments were repeated with 5 min incubation times (**Supplemental Table S1**). The results were similar to those obtained with 30 min incubations. (2) The Michaelis-Menten formalism assumes an excess of substrate over enzyme. Due to the low activity of PAP-β, high enzyme concentrations had to be used to generate measurable AMP incorporation so that, at low primer concentrations, enzyme was in excess over substrate. However, even data points obtained at excess enzyme did not deviate significantly from the fit to the Michaelis-Menten equation. (3) The available protein concentration limited the attainable concentration of the A_46_ꞏPABPN1 complex to a maximum of 0.3 µM. This was below half saturation for PAP-β (**Table 1**), so the determination of steady-state parameters involved a degree of extrapolation.

### Stimulation of polyadenylation by mPSF

Polyadenylation assays with 80 fmol radiolabelled L3pre-A_15_ (Kerwitz et al. 2003), 80 fmol mPSF and poly(A) polymerase (8 fmol PAP-α or –γ or 80 fmol PAP-β) in 20 µl polyadenylation buffer were assembled on ice as described ((Kuhn et al. 2009)). After a 3 min preincubation at 37°C, reactions were started by the addition of 0.5 mM unlabeled ATP. Reactions were stopped at different times by the addition of stop solution (final concentrations 1% SDS, 100 mM NaCl, 10 µg glycogen/reaction and 20 µg proteinase K/reaction). After 30 min incubation at 37°C, the RNA was ethanol precipitated, dissolved in formamide loading buffer, separated on polyacrylamide gels containing 8.3 M urea and visualized by phosphoimaging.

Kinetics of polyadenylation reactions were done as multiples of the 20µL reactions described above. Reactions were started by addition of 0.5 mM ATP after a preincubation for 4 min at 37°C. Aliquots were removed at desired time points and added immediately to vials containing stop solution.

### Pre-mRNA 3’ cleavage assay

The reconstituted cleavage reaction was essentially as described (Schmidt et al. 2022). A standard reaction usually consisted of 10 μl 2x cleavage buffer (40 mM HEPES-KOH pH 8.0, 4 mM DTT, 1 mM MgCl_2_, 1 mM 3’dATP and 8% [w/v] polyvinylalcohol 30-70 kDa), 1 μg *E. coli* tRNA, 50 fmol RNA substrate and up to 8 μl protein mix. For each reaction, this protein mix consisted of 500 fmol each of CFI, CFII, CSTF, mCF3, PAP-ɑ, –β, or –ɣ or TENT1; 60 fmol mPSF; 2500 fmol RBBP6 1-340 and 4 U murine RNase inhibitor (NEB). If CPSF160, CPSF73 or mPSF + mCF3 replaced the canonical protein mix, 500 fmol of each protein were used. Protein preparations used for the reactions were prediluted to 1 μM stock solutions in CDB200 (50 mM HEPES-KOH pH 8.0, 20% glycerol, 1 mM DTT, 0.5 mM EDTA, 200 mM KCL, 0.1%

Tween-20, 0.2 mg/mL RNase-free BSA [Merck]). Reaction mixtures were adjusted to a total volume of 20 μl with CDB200. Reactions were assembled on ice and started by addition of the RNA substrate and transfer to 30°C. After 60 minutes incubation, reactions were stopped and analyzed as described for the polyadenylation assays. To determine the extent of cleavage, the background, the remaining substrate band and the 5′ cleavage fragment band were quantified densitometrically using ImageQuant.

### TENT1 assays and Phosphoinositide stimulation

To test nucleotide incorporation by TENT1, assays were carried out under both TUTase and poly(A) polymerase (PAP) assay conditions. The buffer for the TUTase assay (25 mM HEPES-KOH pH 8.0, 120 mM KCl, 10 mM MgCl_2_, 4 mM DTT, 24% [v/v] glycerol) was adapted from (Trippe et al. 1998). The buffer for TENT1 PAP assays (200 mM Tris-HCl pH 7.9, 5 mM MgCl_2_, 0.08 mM EDTA, 80 mM KCl, 20% (v/v) glycerol, 2 mM DTT, 0.2% [v/v] NP-40) was adapted from (Mellman et al. 2008). A 10 μl standard reaction consisted of TUTase buffer or TENT1 PAP buffer, 0.5 mM ATP or UTP, 1 μCi [α-^32^P]-ATP or [α-^32^P]-UTP, 0.5 μM unlabeled substrate RNA, 10 – 100 nM TENT1 and optionally 50 μM phosphatidylinositide (PI). If not indicated otherwise, reactions were incubated at 37°C for one hour. The RNA was then ethanol precipitated and separated by urea-polyacrylamide gel electrophoresis. Diluted aliquots of the untreated reaction mixtures were also loaded onto the polyacrylamide gel to measure the specific activity of the NTPs. Radioactive RNAs and NTPs were detected by phosphoimaging, and signals were quantified using ImageQuant 5.2 (Cytiva). Phosphatidylinositol (4,5)-bisphosphate and phosphatidylinositol (3,4,5)-trisphosphate were from Avanti Polar Lipids Inc. (product numbers: 850155P, 850156P). Because the exact fatty acid compositions of the phosphoinositides used by (Mellman et al. 2008) and (Laishram and Anderson 2010) were not specified, standard 1,2-dioleoyl derivatives were used here. The lyophilized PIs were dissolved in 10 µL 1% Triton solution by vortexing for 1 min and sonication for another 10 minutes in an ultrasonic bath. PIs were then diluted to 0.5 mM with TENT1 reaction buffer (see above) and mixed again by vortexing.

### Western blotting and antibodies

Polyclonal sera against CPSF160 and CPSF73 were from (Jenny and Keller 1995; Jenny et al. 1996). Monoclonal anti-Flag M2 was from Sigma-Aldrich. Secondary fluorescent antibodies (IRDye800CW) against rabbit or mouse IgG were from Li-Cor Biosciences. Western Blotting was done as previously described (Schonemann et al. 2014).

## SUPPLEMENTAL MATERIAL

Supplemental material is available for this article.

## ACKNOWLEDGEMENTS

The authors are grateful to Anne-Katrin Hoffmeister and Gudrun Scholz for skilful technical assistance, to Ivan Tkachenko and Christine Wagner for initial experiments, to Mario Fiedler, Christiane Rammelt, Georges Martin and Walter Keller for cDNA clones and Christina Weinberg for support and Christian Eckmann for his critical reading of the manuscript. This work was supported by a grant from the Deutsche Forschungsgemeinschaft (WA548/18-1) to EW.

## Notes

### Competing Interest Statement

The authors have declared no competing interest.

## REFERENCES

1. Bieniossek C, Richmond TJ, Berger I. 2008. MultiBac: multigene baculovirus-based eukaryotic protein complex production. Curr Protoc Protein Sci Chapter 5: Unit 5 20.

2. Bienroth S, Keller W, Wahle E. 1993. Assembly of a processive messenger RNA polyadenylation complex. Embo J 12: 585–594.

3. Boreikaite V, Elliott TS, Chin JW, Passmore LA. 2022. RBBP6 activates the pre-mRNA 3’ end processing machinery in humans. Genes Dev 36: 210–224.

4. Boreikaite V, Passmore LA. 2023. 3’-End Processing of Eukaryotic mRNA: Machinery, Regulation, and Impact on Gene Expression. Annu Rev Biochem 92: 199–225.

5. Bosse-Doenecke E, Weininger U, Gopalswamy M, Balbach J, Knudsen SM, Rudolph R. 2008. High yield production of recombinant native and modified peptides exemplified by ligands for G-protein coupled receptors. Protein Expr Purif 58: 114–121.

6. Bresson SM, Conrad NK. 2013. The human nuclear poly(a)-binding protein promotes RNA hyperadenylation and decay. PLoS Genet 9: e1003893.

7. Bresson SM, Hunter OV, Hunter AC, Conrad NK. 2015. Canonical Poly(A) Polymerase Activity Promotes the Decay of a Wide Variety of Mammalian Nuclear RNAs. PLoS Genet 11: e1005610.

8. Casanal A, Kumar A, Hill CH, Easter AD, Emsley P, Degliesposti G, Gordiyenko Y, Santhanam B, Wolf J, Wiederhold K et al. 2017. Architecture of eukaryotic mRNA 3’-end processing machinery. Science 358: 1056–1059.

9. Chan SL, Huppertz I, Yao C, Weng L, Moresco JJ, Yates JR, 3rd, Ule J, Manley JL, Shi Y. 2014. CPSF30 and Wdr33 directly bind to AAUAAA in mammalian mRNA 3’ processing. Genes Dev 28: 2370–2380.

10. Christofori G, Keller W. 1989. Poly(A) polymerase purified from HeLa cell nuclear extract is required for both cleavage and polyadenylation of pre-mRNA in vitro. Mol Cell Biol 9: 193–203.

11. Clerici M, Faini M, Muckenfuss LM, Aebersold R, Jinek M. 2018. Structural basis of AAUAAA polyadenylation signal recognition by the human CPSF complex. Nat Struct Mol Biol 25: 135–138.

12. Colgan DF, Murthy KG, Prives C, Manley JL. 1996. Cell-cycle related regulation of poly(A) polymerase by phosphorylation. Nature 384: 282–285.

13. Contreras X, Depierre D, Akkawi C, Srbic M, Helsmoortel M, Nogaret M, LeHars M, Salifou K, Heurteau A, Cuvier O et al. 2023. PAPgamma associates with PAXT nuclear exosome to control the abundance of PROMPT ncRNAs. Nat Commun 14: 6745.

14. Ding J, Hayashi MK, Zhang Y, Manche L, Krainer AR, Xu RM. 1999. Crystal structure of the two-RRM domain of hnRNP A1 (UP1) complexed with single-stranded telomeric DNA. Genes Dev 13: 1102–1115.

15. Eisen TJ, Eichhorn SW, Subtelny AO, Lin KS, McGeary SE, Gupta S, Bartel DP. 2020. The Dynamics of Cytoplasmic mRNA Metabolism. Mol Cell 77: 786–799 e710.

16. Feral C, Guellaen G, Pawlak A. 2001. Human testis expresses a specific poly(A)-binding protein. Nucleic Acids Res 29: 1872–1883.

17. Fitzgerald DJ, Berger P, Schaffitzel C, Yamada K, Richmond TJ, Berger I. 2006. Protein complex expression by using multigene baculoviral vectors. Nat Methods 3: 1021–1032.

18. Hamilton K, Sun Y, Tong L. 2019. Biophysical characterizations of the recognition of the AAUAAA polyadenylation signal. RNA 25: 1673–1680.

19. Jackson RJ, Hellen CU, Pestova TV. 2010. The mechanism of eukaryotic translation initiation and principles of its regulation. Nat Rev Mol Cell Biol 11: 113–127.

20. Jenny A, Keller W. 1995. Cloning of cDNAs encoding the 160 kDa subunit of the bovine cleavage and polyadenylation specificity factor. Nucleic Acids Res 23: 2629–2635.

21. Jenny A, Minvielle-Sebastia L, Preker PJ, Keller W. 1996. Sequence similarity between the 73– kilodalton protein of mammalian CPSF and a subunit of yeast polyadenylation factor I. Science 274: 1514–1517.

22. Kashiwabara S, Noguchi J, Zhuang T, Ohmura K, Honda A, Sugiura S, Miyamoto K, Takahashi S, Inoue K, Ogura A et al. 2002. Regulation of spermatogenesis by testis-specific, cytoplasmic poly(A) polymerase TPAP. Science 298: 1999–2002.

23. Kashiwabara S, Zhuang T, Yamagata K, Noguchi J, Fukamizu A, Baba T. 2000. Identification of a novel isoform of poly(A) polymerase, TPAP, specifically present in the cytoplasm of spermatogenic cells. Dev Biol 228: 106–115.

24. Kashiwabara SI, Tsuruta S, Okada K, Yamaoka Y, Baba T. 2016. Adenylation by testis-specific cytoplasmic poly(A) polymerase, PAPOLB/TPAP, is essential for spermatogenesis. J Reprod Dev 62: 607–614.

25. Keller RW, Kuhn U, Aragon M, Bornikova L, Wahle E, Bear DG. 2000. The nuclear poly(A) binding protein, PABP2, forms an oligomeric particle covering the length of the poly(A) tail. J Mol Biol 297: 569–583.

26. Kerwitz Y, Kuhn U, Lilie H, Knoth A, Scheuermann T, Friedrich H, Schwarz E, Wahle E. 2003. Stimulation of poly(A) polymerase through a direct interaction with the nuclear poly(A) binding protein allosterically regulated by RNA. Embo J 22: 3705–3714.

27. Keum YS, Han YH, Liew C, Kim JH, Xu C, Yuan X, Shakarjian MP, Chong S, Kong AN. 2006. Induction of heme oxygenase-1 (HO-1) and NAD[P]H: quinone oxidoreductase 1 (NQO1) by a phenolic antioxidant, butylated hydroxyanisole (BHA) and its metabolite, tert-butylhydroquinone (tBHQ) in primary-cultured human and rat hepatocytes. Pharm Res 23: 2586–2594.

28. Kuhn U, Buschmann J, Wahle E. 2017. The nuclear poly(A) binding protein of mammals, but not of fission yeast, participates in mRNA polyadenylation. RNA 23: 473–482.

29. Kuhn U, Gundel M, Knoth A, Kerwitz Y, Rudel S, Wahle E. 2009. Poly(A) tail length is controlled by the nuclear poly(A)-binding protein regulating the interaction between poly(A) polymerase and the cleavage and polyadenylation specificity factor. J Biol Chem 284: 22803–22814.

30. Kumar A, Clerici M, Muckenfuss LM, Passmore LA, Jinek M. 2019. Mechanistic insights into mRNA 3’– end processing. Curr Opin Struct Biol 59: 143–150.

31. Kyriakopoulou CB, Nordvarg H, Virtanen A. 2001. A novel nuclear human poly(A) polymerase (PAP), PAP gamma. J Biol Chem 276: 33504–33511.

32. Laishram RS, Anderson RA. 2010. The poly A polymerase Star-PAP controls 3 ‘-end cleavage by promoting CPSF interaction and specificity toward the pre-mRNA. Embo J 29: 4132–4145.

33. Lee YJ, Lee Y, Chung JH. 2000. An intronless gene encoding a poly(A) polymerase is specifically expressed in testis. FEBS Lett 487: 287-292.

34. Li W, Li W, Laishram RS, Hoque M, Ji Z, Tian B, Anderson RA. 2017. Distinct regulation of alternative polyadenylation and gene expression by nuclear poly(A) polymerases. Nucleic Acids Res 45: 8930–8942.

35. Liudkovska V, Dziembowski A. 2021. Functions and mechanisms of RNA tailing by metazoan terminal nucleotidyltransferases. Wiley Interdiscip Rev RNA 12: e1622.

36. Lund E, Dahlberg JE. 1992. Cyclic 2’,3’-phosphates and nontemplated nucleotides at the 3’ end of spliceosomal U6 small nuclear RNA’s. Science 255: 327–330.

37. Mandel CR, Kaneko S, Zhang H, Gebauer D, Vethantham V, Manley JL, Tong L. 2006. Polyadenylation factor CPSF-73 is the pre-mRNA 3’-end-processing endonuclease. Nature 444: 953–956.

38. Martin G, Keller W. 1996. Mutational analysis of mammalian poly(A) polymerase identifies a region for primer binding and catalytic domain, homologous to the family X polymerases, and to other nucleotidyltransferases. Embo J 15: 2593–2603.

39. Martin G, Keller W, Doublie S. 2000. Crystal structure of mammalian poly(A) polymerase in complex with an analog of ATP. Embo J 19: 4193–4203.

40. Mellman DL, Gonzales ML, Song CH, Barlow CA, Wang P, Kendziorski C, Anderson RA. 2008. A PtdIns4,5P(2)-regulated nuclear poly(A) polymerase controls expression of select mRNAs. Nature 451: 1013–1017.

41. Meyer S, Urbanke C, Wahle E. 2002. Equilibrium studies on the association of the nuclear poly(A) binding protein with poly(A) of different lengths. Biochemistry 41: 6082–6089.

42. Mroczek S, Krwawicz J, Kutner J, Lazniewski M, Kucinski I, Ginalski K, Dziembowski A. 2012. C16orf57, a gene mutated in poikiloderma with neutropenia, encodes a putative phosphodiesterase responsible for the U6 snRNA 3’ end modification. Genes Dev 26: 1911–1925.

43. Perumal K, Sinha K, Henning D, Reddy R. 2001. Purification, characterization, and cloning of the cDNA of human signal recognition particle RNA 3’-adenylating enzyme. J Biol Chem 276: 21791–21796.

44. Raabe T, Bollum FJ, Manley JL. 1991. Primary structure and expression of bovine poly(A) polymerase. Nature 353: 229–234.

45. Schafer P, Tuting C, Schonemann L, Kuhn U, Treiber T, Treiber N, Ihling C, Graber A, Keller W, Meister G et al. 2018. Reconstitution of mammalian cleavage factor II involved in 3’ processing of mRNA precursors. RNA 24: 1721–1737.

46. Schmidt M, Kluge F, Sandmeir F, Kuhn U, Schafer P, Tuting C, Ihling C, Conti E, Wahle E. 2022. Reconstitution of 3’ end processing of mammalian pre-mRNA reveals a central role of RBBP6. Genes Dev 36: 195-209.

47. Schonemann L, Kuhn U, Martin G, Schafer P, Gruber AR, Keller W, Zavolan M, Wahle E. 2014. Reconstitution of CPSF active in polyadenylation: recognition of the polyadenylation signal by WDR33. Genes Dev 28: 2381–2393.

48. Shchepachev V, Azzalin CM. 2013. The Mpn1 RNA exonuclease: cellular functions and implication in disease. FEBS Lett 587: 1858–1862.

49. Shchepachev V, Wischnewski H, Missiaglia E, Soneson C, Azzalin CM. 2012. Mpn1, mutated in poikiloderma with neutropenia protein 1, is a conserved 3’-to-5’ RNA exonuclease processing U6 small nuclear RNA. Cell Rep 2: 855–865.

50. Sheets MD, Stephenson P, Wickens MP. 1987. Products of in vitro cleavage and polyadenylation of simian virus 40 late pre-mRNAs. Mol Cell Biol 7: 1518–1529.

51. Shi Y, Di Giammartino DC, Taylor D, Sarkeshik A, Rice WJ, Yates JR, 3rd, Frank J, Manley JL. 2009. Molecular architecture of the human pre-mRNA 3’ processing complex. Mol Cell 33: 365–376.

52. Stayton MM, Kornberg A. 1983. Complexes of Escherichia coli primase with the replication origin of G4 phage DNA. J Biol Chem 258: 13205–13212.

53. Sullivan KD, Steiniger M, Marzluff WF. 2009. A core complex of CPSF73, CPSF100, and Symplekin may form two different cleavage factors for processing of poly(A) and histone mRNAs. Mol Cell 34: 322–332.

54. Sun Y, Zhang Y, Aik WS, Yang XC, Marzluff WF, Walz T, Dominski Z, Tong L. 2020. Structure of an active human histone pre-mRNA 3’-end processing machinery. Science 367: 700–703.

55. Sun Y, Zhang Y, Hamilton K, Manley JL, Shi Y, Walz T, Tong L. 2018. Molecular basis for the recognition of the human AAUAAA polyadenylation signal. Proc Natl Acad Sci U S A 115: E1419–E1428.

56. Takagaki Y, Ryner LC, Manley JL. 1988. Separation and characterization of a poly(A) polymerase and a cleavage/specificity factor required for pre-mRNA polyadenylation. Cell 52: 731–742.

57. Topalian SL, Kaneko S, Gonzales MI, Bond GL, Ward Y, Manley JL. 2001. Identification and functional characterization of neo-poly(A) polymerase, an RNA processing enzyme overexpressed in human tumors. Mol Cell Biol 21: 5614–5623.

58. Trippe R, Guschina E, Hossbach M, Urlaub H, Luhrmann R, Benecke BJ. 2006. Identification, cloning, and functional analysis of the human U6 snRNA-specific terminal uridylyl transferase. RNA 12: 1494–1504.

59. Trippe R, Richly H, Benecke BJ. 2003. Biochemical characterization of a U6 small nuclear RNA-specific terminal uridylyltransferase. Eur J Biochem 270: 971–980.

60. Trippe R, Sandrock B, Benecke BJ. 1998. A highly specific terminal uridylyl transferase modifies the 3’– end of U6 small nuclear RNA. Nucleic Acids Res 26: 3119–3126.

61. Turtola M, Manav MC, Kumar A, Tudek A, Mroczek S, Krawczyk PS, Dziembowski A, Schmid M, Passmore LA, Casanal A et al. 2021. Three-layered control of mRNA poly(A) tail synthesis in Saccharomyces cerevisiae. Genes Dev 35: 1290–1303.

62. Vi SL, Trost G, Lange P, Czesnick H, Rao N, Lieber D, Laux T, Gray WM, Manley JL, Groth D et al. 2013. Target specificity among canonical nuclear poly(A) polymerases in plants modulates organ growth and pathogen response. Proc Natl Acad Sci U S A 110: 13994–13999.

63. Wahle E. 1991a. A novel poly(A)-binding protein acts as a specificity factor in the second phase of messenger RNA polyadenylation. Cell 66: 759–768.

64. Wahle E. 1991b. Purification and characterization of a mammalian polyadenylate polymerase involved in the 3’ end processing of messenger RNA precursors. J Biol Chem 266: 3131–3139.

65. Wahle E. 1995. Poly(A) tail length control is caused by termination of processive synthesis. J Biol Chem 270: 2800–2808.

66. Wahle E, Martin G, Schiltz E, Keller W. 1991. Isolation and expression of cDNA clones encoding mammalian poly(A) polymerase. Embo J 10: 4251–4257.

67. Warkocki Z, Liudkovska V, Gewartowska O, Mroczek S, Dziembowski A. 2018. Terminal nucleotidyl transferases (TENTs) in mammalian RNA metabolism. Philos Trans R Soc Lond B Biol Sci 373.

68. Weissmann F, Peters JM. 2018. Expressing Multi-subunit Complexes Using biGBac. Methods Mol Biol 1764: 329–343.

69. Weissmann F, Petzold G, VanderLinden R, Huis In ‘t Veld PJ, Brown NG, Lampert F, Westermann S, Stark H, Schulman BA, Peters JM. 2016. biGBac enables rapid gene assembly for the expression of large multisubunit protein complexes. Proc Natl Acad Sci U S A 113: E2564–2569.

70. Xiang K, Tong L, Manley JL. 2014. Delineating the structural blueprint of the pre-mRNA 3’-end processing machinery. Mol Cell Biol 34: 1894–1910.

71. Yamashita S, Takagi Y, Nagaike T, Tomita K. 2017. Crystal structures of U6 snRNA-specific terminal uridylyltransferase. Nat Commun 8: 15788.

72. Yang Q, Nausch LW, Martin G, Keller W, Doublie S. 2014. Crystal structure of human poly(A) polymerase gamma reveals a conserved catalytic core for canonical poly(A) polymerases. J Mol Biol 426: 43–50.

73. Yu S, Kim VN. 2020. A tale of non-canonical tails: gene regulation by post-transcriptional RNA tailing. Nat Rev Mol Cell Biol 21: 542–556.

74. Zhang YX, Sun YD, Shi YS, Walz T, Tong L. 2020. Structural Insights into the Human Pre-mRNA 3 ‘-End Processing Machinery. Mol Cell 77: 800–809.

75. Zhao W, Manley JL. 1996. Complex alternative RNA processing generates an unexpected diversity of poly(A) polymerase isoforms. Mol Cell Biol 16: 2378–2386.

76. Zhuang T, Kashiwabara S, Noguchi J, Baba T. 2004. Transgenic expression of testis-specific poly(A) polymerase TPAP in wild-type and TPAP-deficient mice. J Reprod Dev 50: 207–213.

