## Supplemental Figures and Tables for "Poly(A) polymerases active in reconstituted 3’ processing of mammalian mRNA precursors"

### Supplement

#### Supplemental Figure 1.

**The preference of TENT1 for UTP is observed with different substrate RNAs.**

This experiment corresponds to the one shown in **Figure 6A,** but was performed using PAP assay conditions (see Materials and Methods): AMP or UMP incorporation reactions were done with a 60 min incubation time and different substrate RNAs (see discussion of **Fig. 6A** in main text and Materials and Methods. The same concentrations of nucleotide (0.5 mM), substrate RNA (0.5 µM) and TENT1 (25 nM) were used in all reactions. The figure shows a phosphor image analysis of labeled RNAs separated on a denaturing gel. Size markers are indicated on the right. A band of labeled UAGGGA RNA, which did not become visible, would have been expected at a position corresponding to 46 nt.

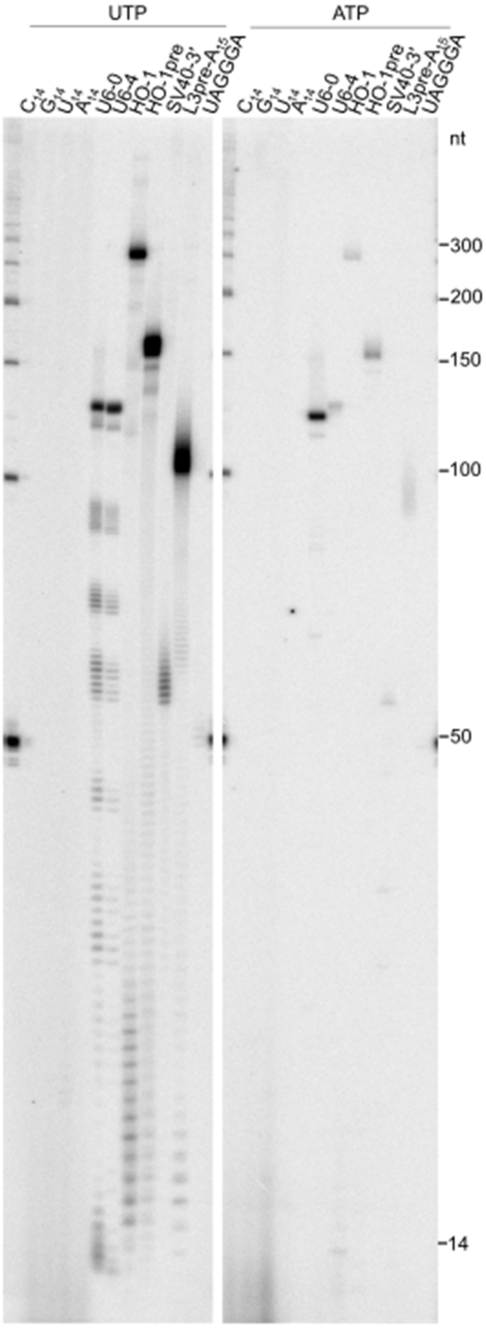

### Supplemental Figure 2.

#### Phosphoinositides have no effect on the activity of purified TENT1 under TUTase assay conditions

This experiment corresponds to the one shown in **Figure 8**, but was performed using TUTase assay conditions (see Materials and Methods): The incorporation of $^{32}P$-labelled AMP or UMP into the unlabeled substrate RNAs HO-1pre, U6-U4 or UAGGGA (0.5µM each) by human TENT1 (25 nM) was assayed. TENT1 was purified either from Sf21 or stable expressing HEK cells treated with tBHQ or solvent. TENT1 stimulation by phosphoinositides was tested by addition of 50µM $PI(4,5)P_2$ (4,5) or, as negative controls, $PI(3,4,5)P_3$ (3,4,5) or none (-) as indicated.

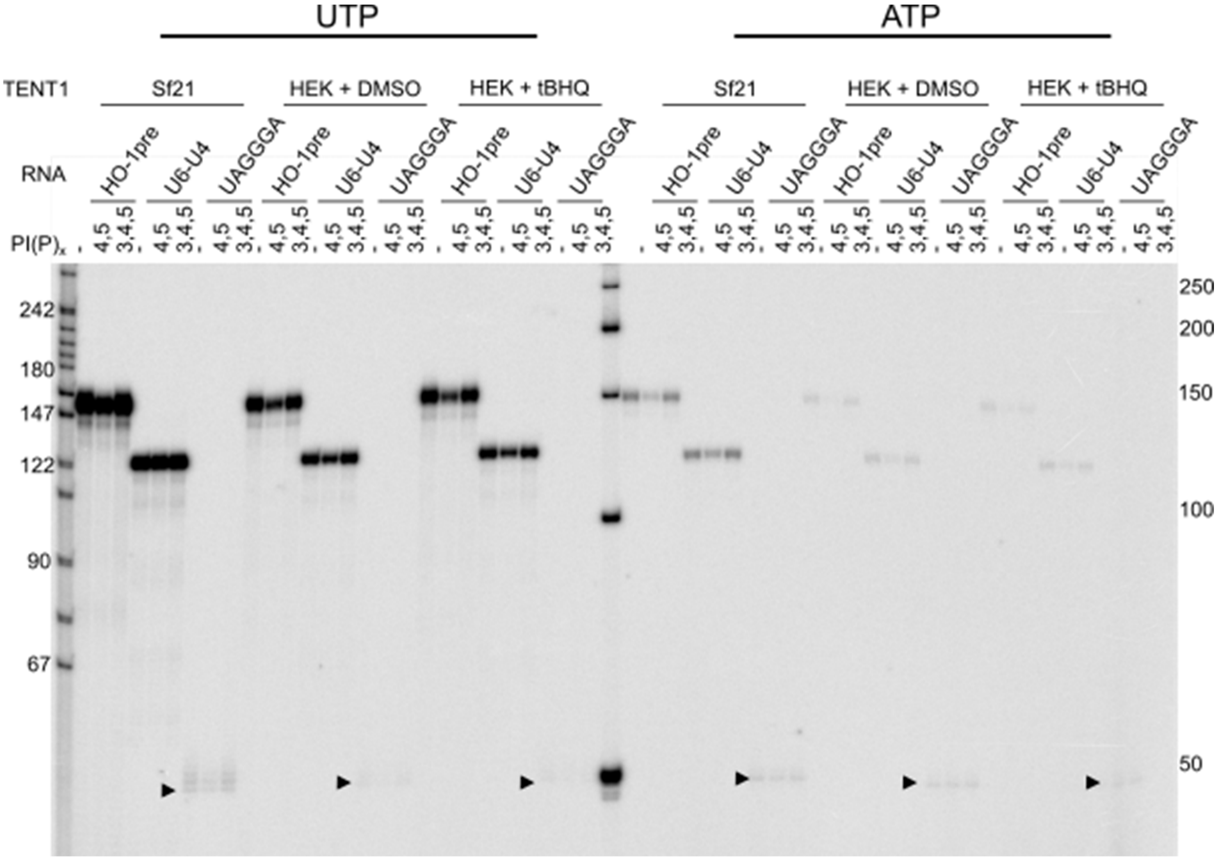

### Supplemental Table 1.

#### Steady-state parameters of canonical poly(A) polymerases

| Substrat | | | PAP-alpha | PAP-beta | PAP-gamma |
|---|---|---|---|---|---|
| **$A_{46}$** | **$V_{max}$** | [µmol/min·mg] | 1.86 ± 0.13 | 2.16 ± 0.16 | 1,40 ± 0.22 |
| | **$K_M$** | [µM] | 4.09 ± 0.44 | 74.78 ± 8.98 | 0.39 ± 0.20 |
| | **$k_{cat}$** | [1/s] | 2.60 ± 0.19 | 2.59 ± 0.19 | 1.96 ± 0.31 |
| | **$k_{cat}/K_M$** | [L/µmol·s] | 0.64 ± 0.03 | 0.03 ± 0.003 | 7.18 ± 4.43 |
| **$A_{46}$/PABPN1** | **$V_{max}$** | [µmol/min·mg] | 4.86 ± 0.27 | 0.93 ± 0.22 | 10.56 ± 1.10 |
| | **$K_M$** | [µM] | 0,080 ± 0.004 | 1.39 ± 0.50 | 0.20 ± 0.09 |
| | **$k_{cat}$** | [1/s] | 6.80 ± 0.37 | 2.40 ± 0.59 | 14.78 ± 1.53 |
| | **$k_{cat}/K_M$** | [L/µmol·s] | 88.10 ± 4.10 | 1.80 ± 0.28 | 92.92 ± 39.33 |
| **Stimulation by PABPN1** | | | 138 | 52 | 13 |

The experiments were carried out as in Table 1 except that 5 min reaction times were used. The results lead to the same conclusions. The somewhat lower $k_{cat}$ values compared to Table 1 are probably mostly due to storage-dependent partial loss of activity of the enzyme preparations. Steady-state parameters were averaged from multiple experiments (PAP-α, n = 3; PAP-β, n = 3; PAP-γ, n = 4). PABPN1 stimulation is given as the quotient of $k_{cat}/K_M$ values.

### Supplemental Table 2: Proteins/ORFs used in this study.

| | | |
|---|---|---|
| hCPSF160 (=CPSF1) | Q10570 | (Schonemann et al. 2014; Schmidt et al. 2022) |
| hCPSF73 (=CPSF3) | Q9UKF6 | SinoBiological, (Schmidt et al. 2022) |
| eYFP | - | (Berger et al. 2004) |
| bovine PAP-α (PAPOLA) | P25500 | (Kuhn et al. 2017) |
| human PAP-β (PAPOLB) | Q9NRJ5 | Genscript |
| human PAP-γ (PAPOLG) | Q9BWT3 | Genscript |
| bovine PABPN1 | Q28165 (NP-776994) | (Kuhn et al. 2017) |
| human TENT1 (Tut1, Star-PAP) | Q9H6E5, (NP_073741, 874aa) | Georges Martin, Walter Keller |
| Human PABPC3 | Q9H361 | Genscript |

### Supplemental Table 3: Affinity-tags and additional amino acids in recombinant proteins of this study

| Protein | N-terminal peptide fusions and additional amino acids |
| --- | --- |
| eYFP | eYFP – RSI. |
| PAP-α | MAHHHHHH – bovinePAP-α. |
| PAP-β | Cleaved Sumo: GVD-hPAP-β.<br>MAHHHHHHVD-PAP-β.<br>HT-tagged: MSYYHHHHHHDYDIPTTENLYFQGAMGIRNSKAYVD-PAP-β. |
| PAP-γ | MAHHHHHHVD-hPAP-γ.<br>Cleaved Sumo: GVD-hPAP-γ.<br>HT-tagged: MSYYHHHHHHDYDIPTTENLYFQGAMGIRNSKAYVD -hPAP-γ. |
| bovine His-PABPN1 | MAHHHHHH – bovinePABPN1. |
| human His-Flag-TENT1 | pLVx: MSHHHHHHHHADYKDDDDKDP-TENT1 (stable expression)<br>pFL: MSHHHHHHHHADYKDDDDKGT-TENT1 (Baculo expression) |
| Flag-CPSF160 | MDYKDDDDKAIA – CPSF160. |
| Flag-CPSF160 (mit CPSF73?) | MDYKDDDDKAIA – CPSF160 – V. |
| Strep-CPSF73 | MWSHPQFEKLA – CPSF73. |

N- or C-terminal protein extensions are listed in single letter code. eYFP – Enhanced yellow fluorescent protein

### Supplemental Table 4: Oligonucleotides used for PCRs, cloning and mutagenesis of constructs and DNA fragments

| Usage | Primer | Sequence |
| --- | --- | --- |
| TENT1 HF-tag | 486 | GATCTATGTCTCATCATCATCATCATCATCACCACGCCGACTACAAGGACGA-<br>CGATGACAAGGGTAC |
| | 487 | CCTTGTCATCGTCGTCCTTGTAGTCGGCGTGGTGATGATGATGATGATGATGA-<br>GACATA |
| TENT1 mutagenesis D216A_D218A | 513 | GTCCATGGCTGTGCTCTTGCCCTCTTCTTGGATCTGGGTG |
| | 514 | CACCCAGATCCAAGAAGAGGGCAAGAGCACAGCCATGGAC |
| HO-1 3’UTR | 511 | GTTCCTGGCTCAGCCTCAAATG |
| | 512 | TGCAGTGAACCAAGATCACG |
| HO-1 3’UTR HindIII/BamHI | 509 | CTCAAGCTTGTTTTTATAGCAGGGTTGGGGT |
| | 510 | TATGGATCCACAGACCAGCTCCTGCCA |
| HO-1 Δ 3’UTR mutagenesis | 518 | GGTCTAACTTTTGTGTGAAATAAGAAACAACATTGTCTGATAGTAG |
| | 520 | CTACTATCAGACAATGTTGTTTCTTATTTCACACAAAAGTTAGACC |
| HO-1 3’UTR pre-cleaved | 882 | TACTATCAGACAATGTTGTTTATTATTTCACAC |
| HO-1 Δ 3’UTR pre-cleaved | 884 | 884 HMOX1_pre_delta rev<br>TACTATCAGACAATGTTGTTTCTTATTTCACACAAAAGTTAGACC |
| snRNA U6-$U_4$ amplification/ cloning | CR54 | GTGCTCGCTTCGGCAGCA |
| | CR62 | AAAATATGGAACGCTTCACG |
| | 517 | GATAAGCTTGTGCTCGCTTCGGCAGCA (generation of BamHI site) |
| | 518 | GGATCCTTTAAAATATGGAACGCTTCACGAA DraI/HindIII |
| snRNA U6 without additional U | 570 | ACTGGATCCTTTTATGGAACGCTTCACGAA AlwI/HindIII |
| His-tag PAP-gamma | 829 | CATGGCTCACCATCACCATCACCATG |
| | 830 | TCGACATGGTGATGGTGATGGTGAGC |
| PAPOLG512 rev | 833 | AAGCTTcTCGAGttaGACATCAGAGAGACTTTGCTTTTTCTTC |
| PAPOLB514 rev | 837 | GAGCTCTCGAGTTATCTACCTTCTGTTGAGTGTGC |

### References

Berger I, Fitzgerald DJ, Richmond TJ. 2004. Baculovirus expression system for heterologous multiprotein complexes. *Nat Biotechnol* **22**: 1583-1587.

Kuhn U, Buschmann J, Wahle E. 2017. The nuclear poly(A) binding protein of mammals, but not of fission yeast, participates in mRNA polyadenylation. *RNA* **23**: 473-482.

Schmidt M, Kluge F, Sandmeir F, Kuhn U, Schafer P, Tuting C, Ihling C, Conti E, Wahle E. 2022. Reconstitution of 3' end processing of mammalian pre-mRNA reveals a central role of RBBP6. *Genes Dev* **36**: 195-209.

Schonemann L, Kuhn U, Martin G, Schafer P, Gruber AR, Keller W, Zavolan M, Wahle E. 2014. Reconstitution of CPSF active in polyadenylation: recognition of the polyadenylation signal by WDR33. *Genes Dev* **28**: 2381-2393.
